# A stress-independent medium factor in red blood cell deformation in shear and extension

**DOI:** 10.64898/2026.12.16.774335

**Authors:** Zhaojie Chai, Hannah P. Palahnuk, Nicolas A. Tobin, Keefe B. Manning, George Em Karniadakis

## Abstract

Damage models for blood-contacting devices assume that the viscous stress sets red blood cell deformation and hemolysis. We tested this with single-cell data from a microfluidic sudden expansion, imaged in a shear-dominated and an extension-dominated window in media of 4.17 and 2.05 cP. Reconstructing the three-dimensional flow, we found that the design contains pairs of conditions with matched Reynolds number, and hence flow history, and pairs with matched viscous stress. In every pair, cells in the less viscous medium were less deformed. Deformation scaled with stress to a power of about 0.1 in both media, times a medium factor of 0.83 in extension and 0.60 in shear. No re-estimate removed the factor. Five other differences between the media cannot produce it. Droplet closures reproduced the matched-stress ratio in extension but neither the weak stress dependence nor the factor in shear. No function of the stress alone can represent this effect.

**Teaser:** At the same stress, red cells deform less in a less viscous medium, by a factor no stress-based damage model can represent.

## Introduction

The deformability of the red blood cell (RBC) lets it pass through capillaries narrower than its diameter and through the interendothelial slits of the spleen (fig. S1) (1, 2). It is widely measured to assess RBC health (3–9), usually in simple shear (10–12) and less often in planar extension (13–15). Blood-contacting devices such as ventricular assist devices, oxygenators and prosthetic valves expose cells to flows in which shear, extension and rotation coexist, at strain rates of 10^3^–10^5^ s^−1^. The damage they cause, hemolysis and sublethal trauma, is still predicted with empirical correlations of stress and exposure time (16) or with droplet-type cell surrogates (17, 18). Such correlations may not carry over between devices. Calibrated for bovine red cells flowing through a capillary tube, a power law of stress and exposure time predicted the relative hemolysis in the benchmark nozzle of the U.S. Food and Drug Administration reasonably well but overpredicted the absolute hemolysis by about three orders of magnitude (19). Calculations also show that one scalar stress can give membrane tensions that differ by up to three orders of magnitude among laminar and turbulent shear and extensional flows (20). Cell-resolved simulations have begun to follow single cells through such flows (21), but single-cell deformation has rarely been measured in them.

Stress-based damage models link the viscous stress, or an equivalent scalar stress (22), and the exposure time directly to the release of hemoglobin, without computing a deformation. Droplet surrogates do compute it. In them the medium enters through the viscosity contrast *λ* and through the relaxation time. The relaxation time sets how fast the shape relaxes and enters the capillary number Ca. In the large-deformation forms, Ca also sets the coefficient of the deformation term (23, 24). In both kinds of model, the viscous stress, or Ca, is the main control of the cell.

This may not hold for a red cell. When the suspending viscosity *μ* changes at fixed stress, so do the viscosity contrast *λ* = *μ*_cyt_*/μ* and the ratio of the membrane viscosity to the medium viscosity. Both enter the dynamics of a cell in shear. Depending on the viscosity contrast and the shear rate, RBCs tank-tread, tumble, roll or take multilobed shapes (25–31). Both the inclination of tank-treading cells (32) and the shear stress at which tumbling cells begin to tank-tread (33) depend on the suspending viscosity. At the same stress, a less viscous medium also means a higher shear rate. The tank-tread frequency rises almost linearly with the shear rate, with a slope that depends at most weakly on the medium viscosity (25, 34). The energy dissipated in the membrane and the cytosol (35) of a tank-treading cell rises strongly with the shear rate (34, 36). At the same stress, a cell in the less viscous medium thus tank-treads faster and may dissipate more energy, so the stress alone need not describe its state. Arora et al. (17) added a tank-treading term to a droplet closure for blood damage.

The medium also changes how far the cells elongate. In steady shear, deformation data from media of different viscosity fall on one curve when plotted against a modified stress 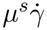 instead of the stress 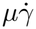, with *s* of 1.5 to 2.3 (3, 37). A more viscous medium thus gives more deformation at the same stress (38). Ektacytometry guidelines recommend a medium of about 30 cP, below which the deformation at constant shear stress depends on the medium viscosity (12). Pfafferott et al. (37) identified the viscosity contrast as a major determinant of cell deformation and orientation. Different exponents in young and old cells suggested to them that the effect is mediated by cellular factors. Fischer and Korzeniewski (39) found that *s* falls from about 2 at 20 cP to 1 at 70 cP and above, and attributed *s* > 1 to viscous stresses in the cytosol and the membrane. Faghih and Sharp (15) found the same sign in a shear channel, with media of 4.2 and 11 cP. At the end of a hyperbolic contraction, however, they found no significant effect of the medium. In media of 1, 4.2 and 11 cP, the aspect ratio followed one curve of the extensional stress.

Palahnuk, Tobin and Manning (40) measured RBC deformation in the sudden expansion of a hyperbolic converging microchannel. They imaged cells in two off-center windows where the velocity gradient has several non-zero components, 300 cells per condition in a top and a side view. The suspending viscosity was 4.17 or 2.05 cP and the flow rate 100, 200 or 400 μL min^−1^. These viscosities lie at the lower end of those used in earlier deformation studies. The 4.17 cP medium approximates the viscosity of blood, and the 2.05 cP medium that of blood at a hematocrit of about 20% (40). The deformation index depended strongly on the suspending viscosity and only weakly on the flow rate. At equal flow rate, however, the cells in the 4.17 cP medium carry 1.9–2.5 times the viscous stress of those in the 2.05 cP medium. Comparisons at equal flow rate therefore mix the effect of the medium with that of the stress. The same group had calibrated a modified droplet model, intended for hemolysis prediction, on cells in a shear channel and in this channel (24).

It is therefore still open whether a less viscous medium gives less deformation at the same stress in a flow that mixes shear and extension, at the low viscosities of device tests, and what form such an effect takes. We answer this with the per-cell data of Palahnuk et al. (40). A reconstruction of the three-dimensional flow shows that their 2 × 3 design contains pairs of conditions with matched Reynolds number, and hence flow history, and pairs with matched viscous stress. In these pairs the medium changes the deformation by a factor that does not depend on the stress, 0.83 in extension and 0.60 in shear (Fig. 1). The factor remains when the ratios are estimated in other ways, and five other differences between the members of a pair, the imaging among them, cannot produce it. Droplet closures reproduce the matched-stress ratio in extension but neither the weak stress dependence nor the factor in shear.

**Fig. 1.**
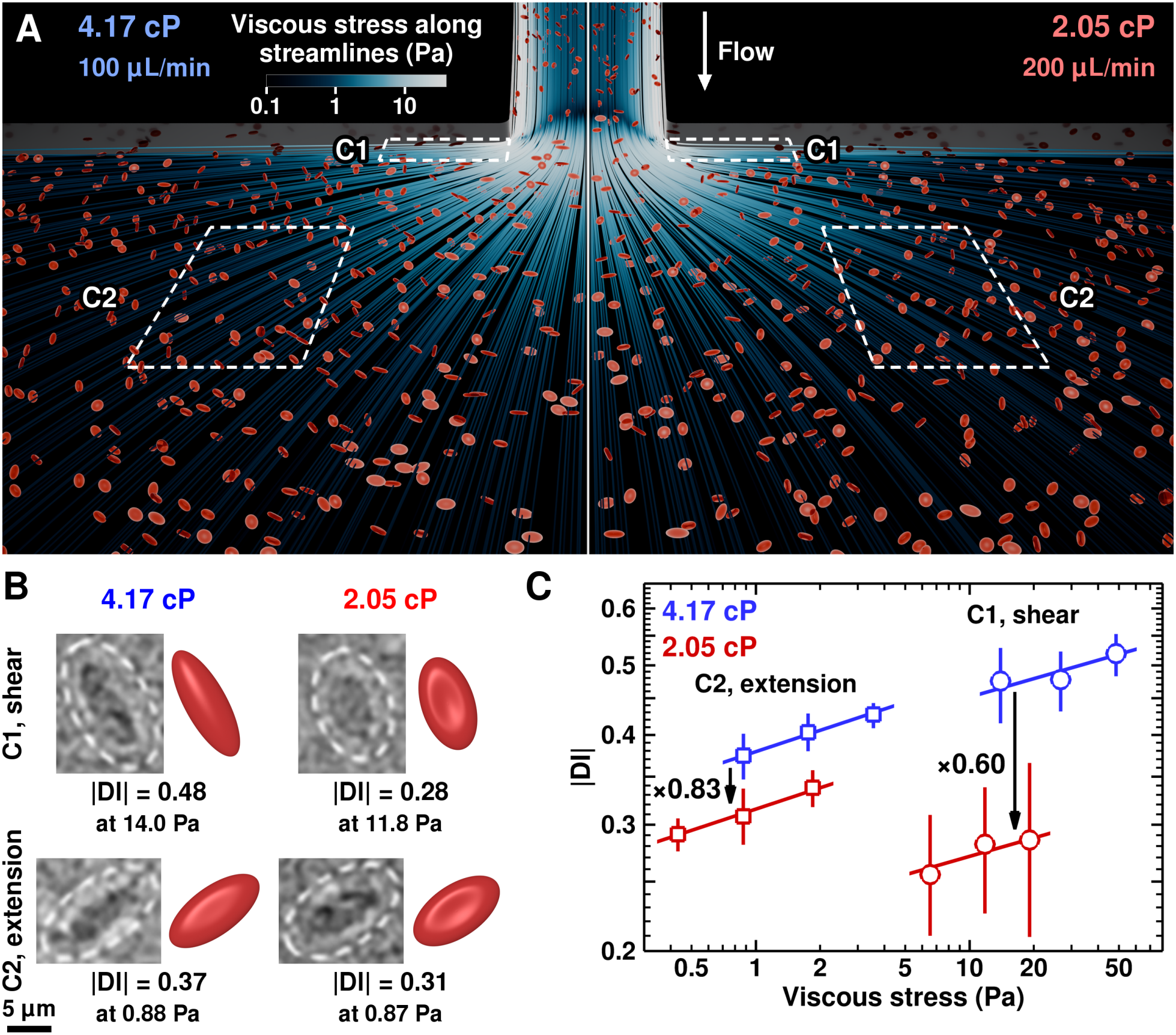
At the same viscous stress, red cells deform less in the less viscous medium. (**A**) A matched-stress pair in the channel of Palahnuk et al. (40), seen from above and downstream of the expansion: 4.17 cP at 100 μL min^−1^ left of the centerline (white line) and 2.05 cP at 200 μL min^−1^ right of it, each half from our reconstruction of its own flow. Streamlines are colored by the local viscous stress 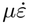 on one logarithmic scale. Dashed outlines mark the imaging windows C1 and C2 at mid-depth (Fig. 2), mirrored onto the 2.05 cP half because the experiments imaged one side. The cells are illustrative, with shapes and angles sampled from the measured cells (Materials and Methods). (**B**) For each window and medium of this pair, an imaged cell (left; as in Fig. 3B, adapted from (40)) and, aligned with it, the rest shape of our previous RBC model (Fig. 6A) stretched in its plane to the mean top-view |DI| (right; OVITO (65)), at one scale; below, mean |DI| and window-mean viscous stress. (**C**) Mean |DI| against the window-mean viscous stress from the original mid-plane fields, with 95% hierarchical-bootstrap intervals, in C1 (circles) and C2 (squares) at 4.17 cP (blue) and 2.05 cP (red); the flow rate rises from left to right (100, 200 and 400 μL min^−1^). Lines show Eq. 1 with one exponent for both media; arrows give the medium factor *R*_*S*_ of each window. Each condition comprises 300 cells from six experiments.

## Results

### Two windows sample shear-dominated and extension-dominated flow

Palahnuk et al. (40) imaged human red cells in a 35 μm deep channel that narrows hyperbolically to a 150 μm wide throat and then expands suddenly (Fig. 2A and fig. S2). The images come from two windows on one side of the expansion: C1, next to the corner, and C2, in the expanding jet (Fig. 2B). The cells were suspended in dextran media of 4.17 and 2.05 cP and imaged at flow rates of 100, 200 and 400 μL min^−1^. Each window was imaged in a top view of the mid-depth plane, along *z*, and in a side view along *y* (planes 1 and 2 of the original study). An ellipse fitted to each cell gives the deformation index DI = (*a* − *b*)/(*a* + *b*), with *a* the axis closest to the flow direction (40), and the orientation angle *θ* of the major axis, from −90° to +90° (Fig. 2C). Each condition comprises 300 cells per view from six independent experiments, each with blood from a different donor (Materials and Methods). DI is positive for a cell stretched along the flow and negative for one compressed along it. In the top view it is positive for every C1 cell and negative for every C2 cell, so we use |DI| throughout. Mean angles are axial means, in which +90° and −90° describe the same axis (text S1). Unless stated otherwise, |DI| and angles are those of the top view.

**Fig. 2.**
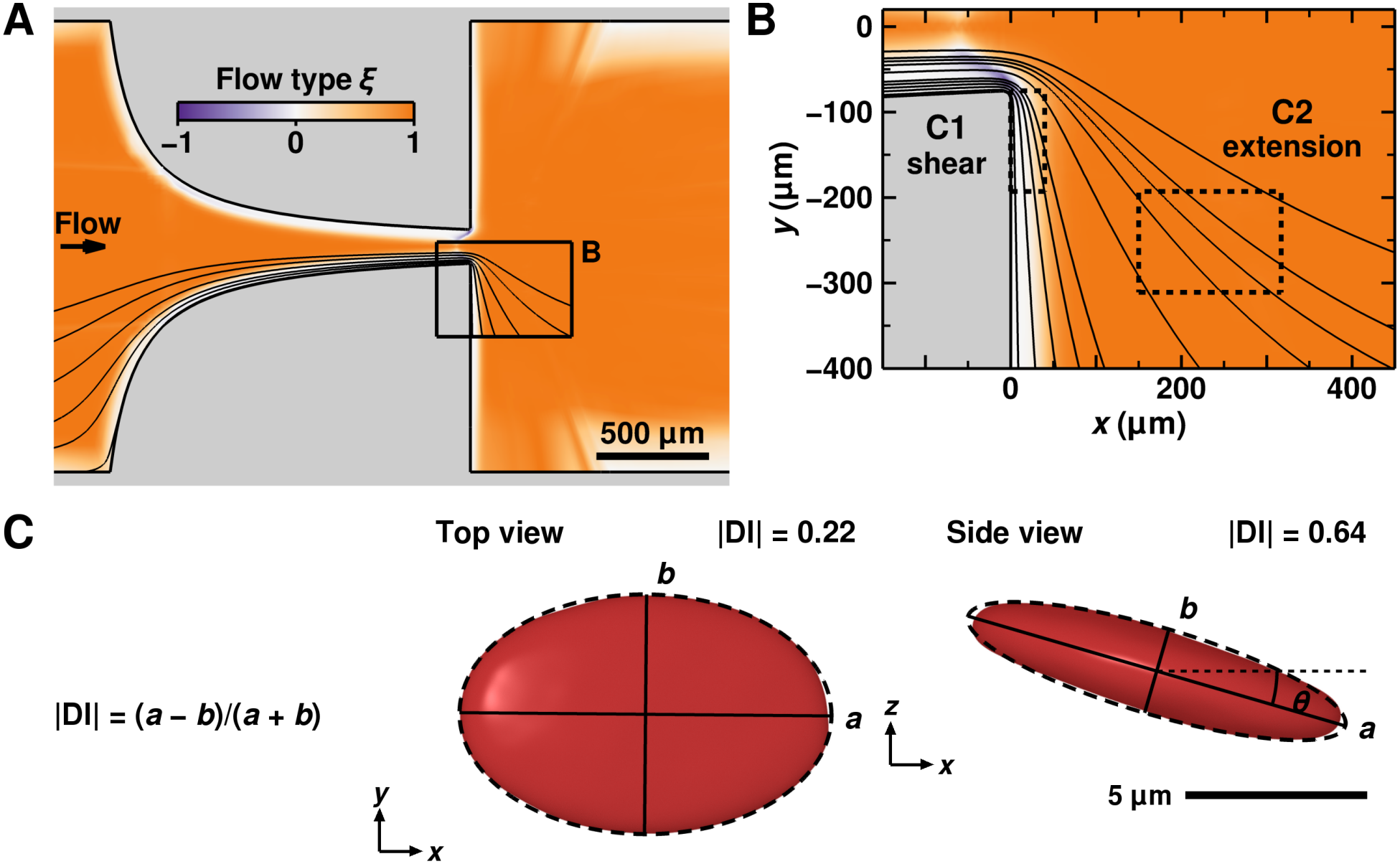
The two imaging windows sample shear-dominated and extension-dominated flow. (**A**) Top view of the hyperbolic contraction and sudden expansion of Palahnuk et al. (40), to scale from the dimensions they report (inlet and outlet continue beyond the panel), colored by the flow-type parameter *ξ* in the mid-plane (−1, rotation; 0, simple shear; 1, planar extension) from the velocity-gradient fields of the original study at 4.17 cP and 100 μL min^−1^. Lines are mid-plane pathlines of our reconstruction through the two imaging windows; the box marks the region of (B). (**B**) The expansion corner with the windows (dashed): C1 in the shear layer along the corner, C2 in the irrotational expanding jet. Fig. S3A shows the six conditions. (**C**) Reading a cell, here one simulated cell seen from above and from the side. An ellipse fitted to the silhouette (here the one with the same second moments, dashed) gives the axes *a* and *b*, |DI| and the angle *θ* of the major axis from +*x*. The top view looks along *z*, the side view along *y*. Only |DI| is used, because the sign of the top-view index is the same for all cells of a window (text S1). The cell is a frame of a dissipative particle dynamics (DPD) simulation in simple shear at 1.69 Pa (flow along *x*, shear gradient along *z*), rendered with OVITO (65), and is not from the experiments.

We characterized the two windows with the mid-plane velocity-gradient fields of the original study (Fig. 2, A and B, and fig. S3A) and three measures (Materials and Methods). The principal in-plane strain rate 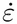 gives the viscous stress 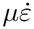. The flow-type parameter *ξ* is −1 for rotation, 0 for simple shear and +1 for planar extension. A non-linearity index, *D* |*∇***L**|/|**L**|, measures how much the velocity gradient **L** changes across one cell diameter.

The two windows differ in kinematics (Table 1). C1 is dominated by shear. Its flow type *ξ* is −0.02 to 0.17, the half-vorticity is 0.9–1.2 times the strain rate, and the strain rate varies by a factor of about 7 across the window. Its non-linearity index of 0.43–0.64 means that the velocity gradient changes by about half across one cell. C2 is dominated by planar extension. Its flow type *ξ* is 0.99 on average, with a tenth percentile above 0.96. Its strain rate is 1.05–1.12 times that of the half-plane Hele-Shaw source flow 3*Q/*(2*πhr*^2^), with *Q* the flow rate, *h* the channel depth and *r* the distance from the throat, and its non-linearity index is 0.07.

**Table 1.** Throat Reynolds numbers and window-averaged mid-plane kinematics. Re is the throat Reynolds number (Materials and Methods); the other columns are from the original mid-plane fields: area-weighted strain rate, flow type *ξ*, stretching axis (axial mean, counter-clockwise from +*x*) and median non-linearity index. Conditions are given as viscosity and flow rate in μL min^−1^.

|  |  | C1 |  |  |  | C2 |  |  |  |
| Condition | Re | *ε̇* (s<sup>−1</sup>) | *ξ* | axis | *D*\|∇**L**\|/\|**L**\| | *ε̇* (s<sup>−1</sup>) | *ξ* | axis | *D*\|∇**L**\|/\|**L**\| |
|---|---|---|---|---|---|---|---|---|---|
| 4.17 cP, 100 | 4.4 | 3351 | 0.17 | −17.3° | 0.64 | 210 | 0.99 | 39.2° | 0.066 |
| 4.17 cP, 200 | 8.7 | 6405 | 0.13 | −17.4° | 0.61 | 421 | 0.99 | 38.9° | 0.067 |
| 4.17 cP, 400 | 17.5 | 11623 | 0.05 | −16.5° | 0.53 | 851 | 0.99 | 37.7° | 0.067 |
| 2.05 cP, 100 | 8.8 | 3190 | 0.12 | −17.4° | 0.60 | 211 | 0.99 | 38.8° | 0.067 |
| 2.05 cP, 200 | 17.6 | 5762 | 0.05 | −16.3° | 0.52 | 426 | 0.99 | 37.6° | 0.067 |
| 2.05 cP, 400 | 35.2 | 9322 | −0.02 | −9.0° | 0.43 | 901 | 0.99 | 33.4° | 0.072 |

Inertia matters in the corner region at throat Reynolds numbers Re of 4–35 (Table 1). At the same flow rate the C1 strain rate at 2.05 cP is 0.95, 0.90 and 0.80 times that at 4.17 cP (100, 200 and 400 μL min^−1^), whereas in the jet the ratio is 1.00–1.06. The original study describes C1 as combining extension with wall shear and C2 as compression followed by extension, rotation and shear along the streamline (40). Averaged over the window, C1 is close to simple shear and C2 to planar extension. In both windows, however, the velocity gradient has at least four non-zero components, and neither the flow histories nor the straining are uniform within a window (40). We therefore call C1 the shear-dominated window and C2 the extension-dominated window.

### Matched pairs separate the medium from the stress

At equal flow rate the two media differ in stress as well as in viscosity, but the 2 × 3 design contains pairs of conditions that isolate the medium. The throat Reynolds numbers of 4.17 cP at flow rate 2*Q* and 2.05 cP at *Q* agree within 1% (Table 1). Because the flow is steady and the geometry fixed, these two conditions have the same flow in dimensionless form, and their cells the same dimensionless history. The cells undergo the same strains along their paths, only at different rates. In the extension-dominated window C2, a Stokes source flow, 4.17 cP at *Q* and 2.05 cP at 2*Q* instead have nearly the same viscous stress 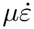. The design contains two kinds of matched pairs (Fig. 3A). The two matched-Reynolds pairs share the dimensionless history and differ in stress by a factor of 4. The two matched-stress pairs share the stress and, in C2, the dimensionless history. In the shear-dominated window C1, their stress ratios are 0.85 and 0.72 (Table 2). Within each pair the media differ in the viscosity contrast. With a cytosolic viscosity of 6 cP (5), as assumed in the original study, it is *λ* = 1.44 at 4.17 cP and 2.93 at 2.05 cP.

**Table 2.** Ratio of mean |DI|, 2.05 cP over 4.17 cP, for the same-flow-rate, matched-Reynolds and matched-stress pairs. The C1 and C2 ratios are measured (top view), with 95% intervals in brackets from independent resampling of the two conditions. The other columns describe the flow: the Re ratio follows from the flow rates and the fluid properties, the stress ratios are window means of 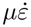 from the original mid-plane fields (Table 1), and the dimensionless history comes from our reconstruction of the flow.

| Pair | Flow rates 4.17 : 2.05 | Re ratio | stress ratio C1 / C2 | dimensionless history | C1 ratio | C2 ratio |
|---|---|---|---|---|---|---|
| same flow rate | 100 : 100 | 2.01 | 0.47 / 0.49 | C2 same, C1 differs | 0.54 [0.43, 0.68] | 0.78 [0.71, 0.85] |
| same flow rate | 200 : 200 | 2.01 | 0.44 / 0.50 | C2 same, C1 differs | 0.59 [0.46, 0.73] | 0.76 [0.68, 0.85] |
| same flow rate | 400 : 400 | 2.01 | 0.39 / 0.52 | C2 same, C1 differs | 0.55 [0.40, 0.71] | 0.79 [0.74, 0.85] |
| matched Re | 200 : 100 | 1.007 | 0.24 / 0.25 | same in both | 0.54 [0.43, 0.66] | 0.72 [0.66, 0.78] |
| matched Re | 400 : 200 | 1.007 | 0.24 / 0.25 | same in both | 0.54 [0.43, 0.66] | 0.72 [0.65, 0.80] |
| matched stress | 100 : 200 | 4.03 | 0.85 / 1.00 | C2 same | 0.59 [0.46, 0.75] | **0.82 [0.73, 0.92]** |
| matched stress | 200 : 400 | 4.03 | 0.72 / 1.05 | C2 same | 0.60 [0.43, 0.78] | **0.84 [0.77, 0.91]** |

**Fig. 3.**
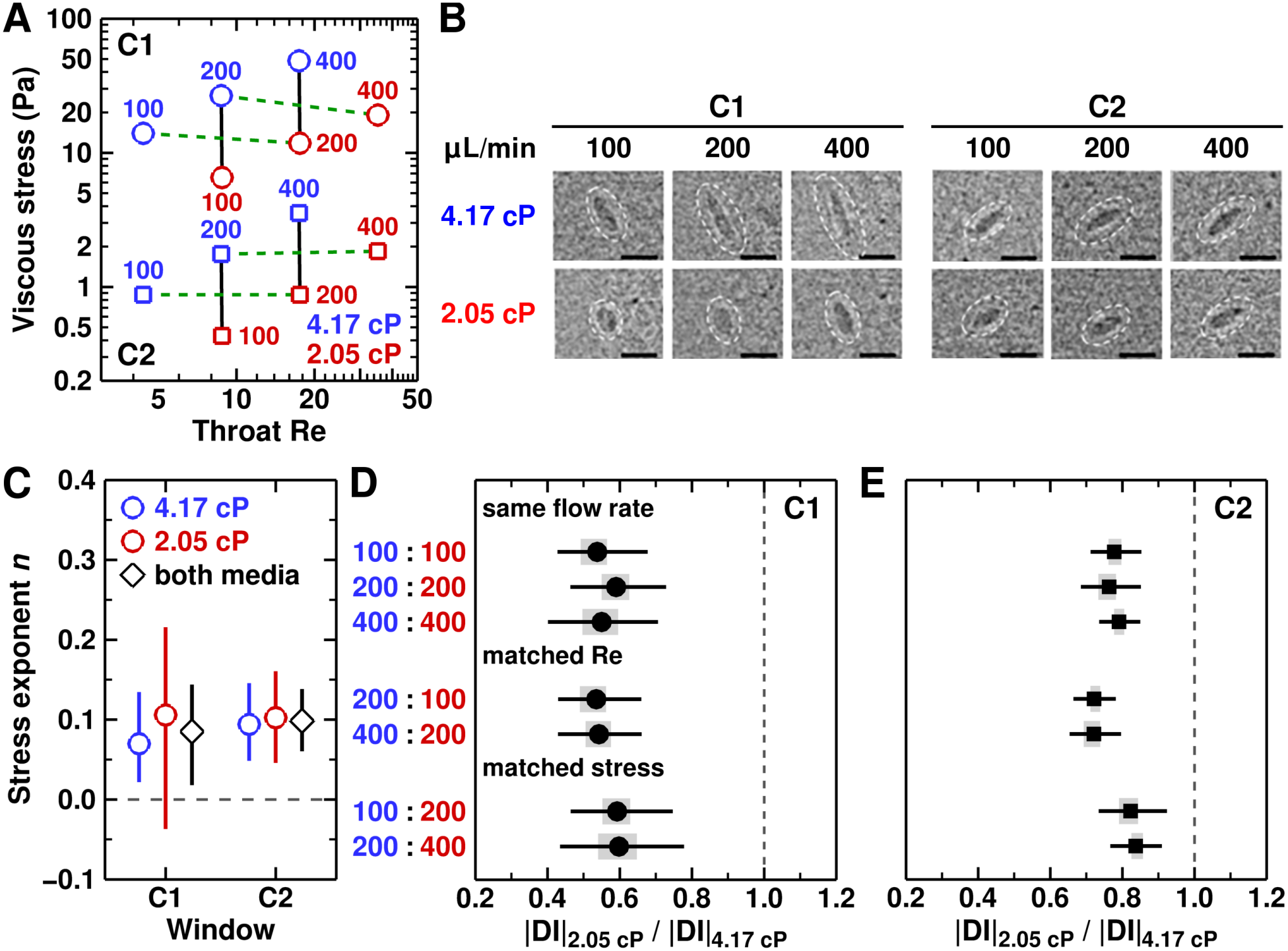
Matched pairs and the medium factor. (**A**) The design: window-mean viscous stress against throat Reynolds number for the six conditions in C1 (circles) and C2 (squares) at 4.17 cP (blue) and 2.05 cP (red); numbers give the flow rate in μL min^−1^. Solid black lines join the matched-Reynolds pairs and dashed green lines the matched-stress pairs (Table 2). (**B**) Top-view cell images for each window and condition, adapted from Figs. 4 and 5 of Palahnuk et al. (40) with the dashed ovals that mark the cells there; scale bars, 10 μm. (**C**) Stress exponent *n* of Eq. 1 fitted to each medium alone (blue, red) and to both media together (diamonds), with 95% bootstrap intervals (Materials and Methods). (**D** and **E**) Ratio of mean |DI|, 2.05 cP over 4.17 cP, with 95% intervals, for each pair of conditions in C1 (D) and C2 (E); row labels give the flow rates in μL min^−1^ at 4.17 cP (blue) and 2.05 cP (red). Top view, with the range of the ratio when any one of the twelve experiments is left out (gray bars). The dashed line marks no effect. In (C) to (E) each condition comprises 300 cells from six experiments.

To check these matches along the paths of the cells, we reconstructed the three-dimensional flow by solving the steady laminar Navier–Stokes equations in the channel with OpenFOAM v7 (41) (Materials and Methods). The window-mean strain rates of the reconstruction agree with the original mid-plane fields to within 1.1% in C1 and 0.5% in C2 (text S2 and fig. S3, B and C). Because the flow is steady, pathlines are streamlines. We followed the pathlines through each window, at three depths, upstream to the inlet and downstream to the outlet (Materials and Methods). Along them we recorded the full velocity gradient *L*_*ij*_ = *∂u*_*i*_*/∂x*_*j*_ (fig. S4 and table S1). In the matched-Reynolds pairs the strain rate per unit flow rate and the strains accumulated along the pathlines agree within 1% in both windows, and the flow type within 0.01 (Table 1 and table S1). In C2 the window-mean viscous stresses of 4.17 cP at *Q* and 2.05 cP at 2*Q* differ by 0.2 and 5% in the two pairs, and their medians over the pathlines through the window by less than 1.5%. Under the separable law introduced below, a 5% difference in stress changes the expected ratio by only 0.5%.

All cells arriving in C2 have the same dimensionless history. In every condition they accumulate a strain of 2.08–2.16 after the throat and 2.42–2.54 in the contraction, where the centerline Hele-Shaw estimate is ln(1000/75) = 2.59. Their residence time is proportional to 1*/Q* within 3%. The conditions in C2 therefore differ only in the time scale, that is, in the capillary number, and in the properties of the medium. Cells arriving in C1 travel along near-wall paths through the contraction and the throat. There they meet peak strain rates of 10^4^–10^5^ s^−1^, accumulate strains of 24–107 in the contraction and spend 3–7 ms above 10^3^ s^−1^. The strain accumulated after the throat grows with Re, from 1.35 to 2.33. All these exposure times (0.6–2.6 ms in C2, 3–7 ms of high strain rate in C1) are far shorter than the shape-recovery time of the RBC, about 0.1 s (42).

### The medium scales deformation by a stress-independent factor

Table 2 gives the ratio of mean |DI|, 2.05 cP over 4.17 cP, for all seven pairs. At matched stress in the extension-dominated window C2, which also means the same capillary number and the same dimensionless history, the 2.05 cP cells are 16–18% less deformed than the 4.17 cP cells (Fig. 1, B and C). The ratios are 0.82 [0.73, 0.92] and 0.84 [0.77, 0.91], and neither interval contains 1. In the shear-dominated window C1 the ratio is 0.54–0.60 in every pairing, for stress ratios from 0.24 to 0.85. Within one medium, by contrast, a fourfold increase in flow rate raises the stress 2.9–4.3-fold but |DI| by only 14–16% in C2 and 9–12% in C1. The stress, or the capillary number, therefore does not determine the deformation by itself.

The per-condition statistics (text S3; figs. S5 and S6; table S2) recover the effects reported by Palahnuk et al. (40). |DI| is higher in the more viscous medium, by 69–86% in C1 and 26–31% in C2. It rises by only 0.03–0.05 for a fourfold increase in flow rate. Between the windows, the lower |DI| of C1 relative to C2 at 2.05 cP has an interval that includes no difference. In the side view, |DI| is 0.21–0.25 in all twelve conditions. Fig. 3B shows the example cells that Palahnuk et al. (40) published for each condition.

These numbers follow a simple law, which we call the separable law because the medium and the stress enter as separate factors,

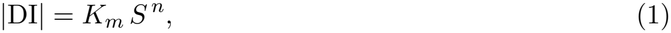

where *S* is the window-mean viscous stress 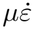 from the original mid-plane fields (Table 1), *K*_*m*_ a factor of the medium and *n* one exponent for both media. The ratio at matched stress is then the medium factor *R*_*S*_ = *K*_2.05_*/K*_4.17_, and the ratio of any other pair is *R*_*S*_ times its stress ratio to the power *n*. We fitted the six condition means of each window by least squares in logarithms, with intervals from hierarchical bootstrap replicates (Materials and Methods; Fig. 1C and Fig. 3C).

In C2 the exponents fitted to each medium alone agree. They are 0.094 [0.048, 0.146] at 4.17 cP and 0.102 [0.046, 0.161] at 2.05 cP, a difference of 0.008 [−0.069, 0.081]. The common exponent is 0.098 [0.060, 0.138], and the medium factor is *R*_*S*_ = 0.83 [0.77, 0.89]. The rms residual of the fit, 0.006 in logarithmic units, is a third of the residual that sampling noise alone produces (0.020, the rms spread of the residuals over the bootstrap replicates). The law also reproduces the matched-Reynolds ratio, *R*_*S*_ × 0.246 ^*n*^ = 0.724 against 0.721 observed. Since the same six means enter the fit, this agreement is a consistency check only. In C1 the exponents are less well determined, 0.070 [0.022, 0.135] and 0.106 [−0.037, 0.216], a difference of 0.036 [−0.120, 0.154]. Their common value is 0.085 [0.018, 0.144], so the stress dependence is weak but not zero. The medium factor is *R*_*S*_ = 0.60 [0.45, 0.77], and the law gives 0.532 for the matched-Reynolds ratio against 0.539 observed (rms residual 0.020, against 0.028 from sampling noise).

The design also contains a crossed pair, 2.05 cP at 400 against 4.17 cP at 100 μL min^−1^, in which the 2.05 cP cells carry the higher stress, 2.11 times that of the 4.17 cP cells in C2 and 1.37 times in C1. These cells are still less deformed, with ratios of 0.90 [0.82, 0.99] in C2 and 0.60 [0.43, 0.79] in C1. Under Eq. 1, the stress on the 2.05 cP cells would have to rise 6.5-fold [2.5, 46] to undo the medium effect in C2. In C1 it would have to rise at least 7-fold. The upper end of the interval lies far beyond any stress in the design, because *n* may be as small as 0.02. The medium thus acts as a factor that does not depend on the stress, 0.83 in extension and 0.60 in shear.

### Re-estimation and confounders do not remove the effect

Each ratio of Table 2 rests on twelve experiments of fifty cells. We re-estimated every ratio in several ways (Fig. 3, D and E). All top-view ratios stay below 1 in every re-estimate. Leaving out any one of the twelve experiments of a pair keeps the ratios within 0.49–0.65 in the shear-dominated window C1 and 0.69–0.86 in the extension-dominated window C2. An exact permutation test, which does not rely on the bootstrap, gives *p ≤* 0.011 for every ratio of Table 2. It compares each ratio with all 924 ways of splitting the twelve experiment means of a pair into two groups of six. In 10 of the 14 pair–window rows every 2.05 cP experiment mean lies below every 4.17 cP one, and in the other four, five of the six do.

The ratio is below 1 at every quantile from the 10th to the 90th (fig. S7, A and B). Only at matched stress in C2 do the upper limits of the 90th-percentile intervals reach 1.01. The side view shows no effect on the magnitude: its ratios are 1.01–1.14, and every interval contains 1 (fig. S8).

Five other differences between the members of a pair cannot produce the medium effect (Table 3; text S4). Blur during the 3 μs exposure changes no ratio by more than 0.003 at half contrast. In the worst case its removal would raise the C2 matched-stress ratios to 0.86 and 0.92 and lower all C1 ratios. A uniform outline error tied to the refractive index of the medium would have to make the apparent area of the 2.05 cP cells 1.50–1.60 times larger to produce the factor of C2. Such an error would also act in the side view, which shows no reduction. The cell Reynolds number is at most 0.073, so no effect of inertia at the scale of the cell is expected. The pairs stay matched at all three depths sampled, and refitting Eq. 1 at any of them changes *n* and *R*_*S*_ by at most 0.004. The 4.17 cP medium also has the higher osmolality (321 against 294 mOsm/kg), so its cells are about 5% smaller in volume (43). If the osmolality acts as in osmotic-gradient ektacytometry (44), it lowers their deformation and so works against the observed effect.

**Table 3.** Confounders of the medium effect and their bounds. Ratios are of the mean |DI|, 2.05 cP over 4.17 cP.

| Confounder | Size | Effect on the ratios |
|---|---|---|
| Exposure blur (3 µs) | 0.2–1.4 µm at the median speed | at most 0.003 at half contrast; worst case, blur removed: C2 matched stress 0.82 / 0.84 → 0.86 / 0.92, C2 same flow rate up by ≤ 0.03, all other ratios lower |
| Optical contrast | 13.5 against 6.5 wt% dex-tran | a uniform outline error would need 0.81–0.89 µm for 0.83 and 2.62–2.89 µm for 0.60 (apparent area ×1.50–1.60 and ×2.95–3.37); side-view ratios 1.01–1.14 |
| Cell-scale inertia | Re<sub>cell</sub> ≤ 0.073 (C1), ≤ 0.007 (C2) | none expected |
| Depth in the channel | pathlines 0.5–8.5 µm below the mid-plane | pairs stay matched: matched-Re stress ratio 0.245–0.246, strain ratio 1.000–1.002; C2 matched stress: stress ratio 0.99–1.01, strain ratio 0.97–0.99; *n* and *R<sub>S</sub>* change by ≤ 0.004 |
| Osmolality | 321 against 294 mOsm/kg; volume about 5% smaller at 4.17 cP | at equal osmolality the ratios would be lower (sign from ektacytometry (44)); size not bounded |

### The medium acts most on the least deformed cells

A ratio of means does not show whether the medium scales the deformation of every cell by the same factor or acts on some cells more than on others. Fig. S7, A and B, compares the two members of each matched pair of Table 2 quantile by quantile. If the 2.05 cP distribution were the 4.17 cP one scaled, the quantile ratio would not depend on the quantile level. In both windows it rises with the level.

In the extension-dominated window C2 the ratio rises from the 10th to the 90th percentile, so the medium reduces the deformation of the least deformed cells most. At matched stress it rises from 0.66 [0.47, 0.92] and 0.73 [0.57, 0.86] to 0.92 [0.84, 1.01] and 0.92 [0.85, 1.01], and at matched Reynolds number from 0.48 and 0.52 to 0.83 and 0.85. In C2 the 90th-percentile ratio is 1.27–1.73 times the 10th-percentile ratio, and the interval of this quotient excludes 1 in six of the seven pairs. The seventh, matched stress 100 : 200, has the interval [0.98, 1.98]. A single Gaussian is still preferred to a two-component mixture at every flow rate in C2 at 2.05 cP (text S5), so in C2 a single population shifts, but not by a uniform factor.

In the shear-dominated window C1 the rise with the quantile level is steeper. Over all seven pairs, the 10th-percentile ratios are 0.24–0.35 and the 90th-percentile ratios 0.71–0.79, 2.07–3.09 times larger. The original study likewise found wider and flatter distributions of DI and angle at 2.05 cP than at 4.17 cP at every location it sampled, especially for the angles in compressive and mixed flow. It attributed the difference to a weaker viscous stabilization of the cells in the less viscous medium, and the spread in general to the variability of the cells, including their age (40).

In shear, 35–41% of the 2.05 cP cells have |DI| < 0.2, against 2–5% at 4.17 cP (8–20% and 1–4% in C2), and the distribution is broad (Fig. 4A). Models of the distribution, compared by the Bayesian information criterion, leave two readings open (text S5). In the first, the cells form two components shared by the six experiments, round-looking cells with |DI| = 0.16–0.17 and elongated cells with |DI| = 0.38–0.40. The share of round-looking cells, *p*_L_, then varies between samples. In the second reading, the cells form one skewed population whose mean varies between samples. At 4.17 cP and in C2 the fits describe a single population.

**Fig. 4.**
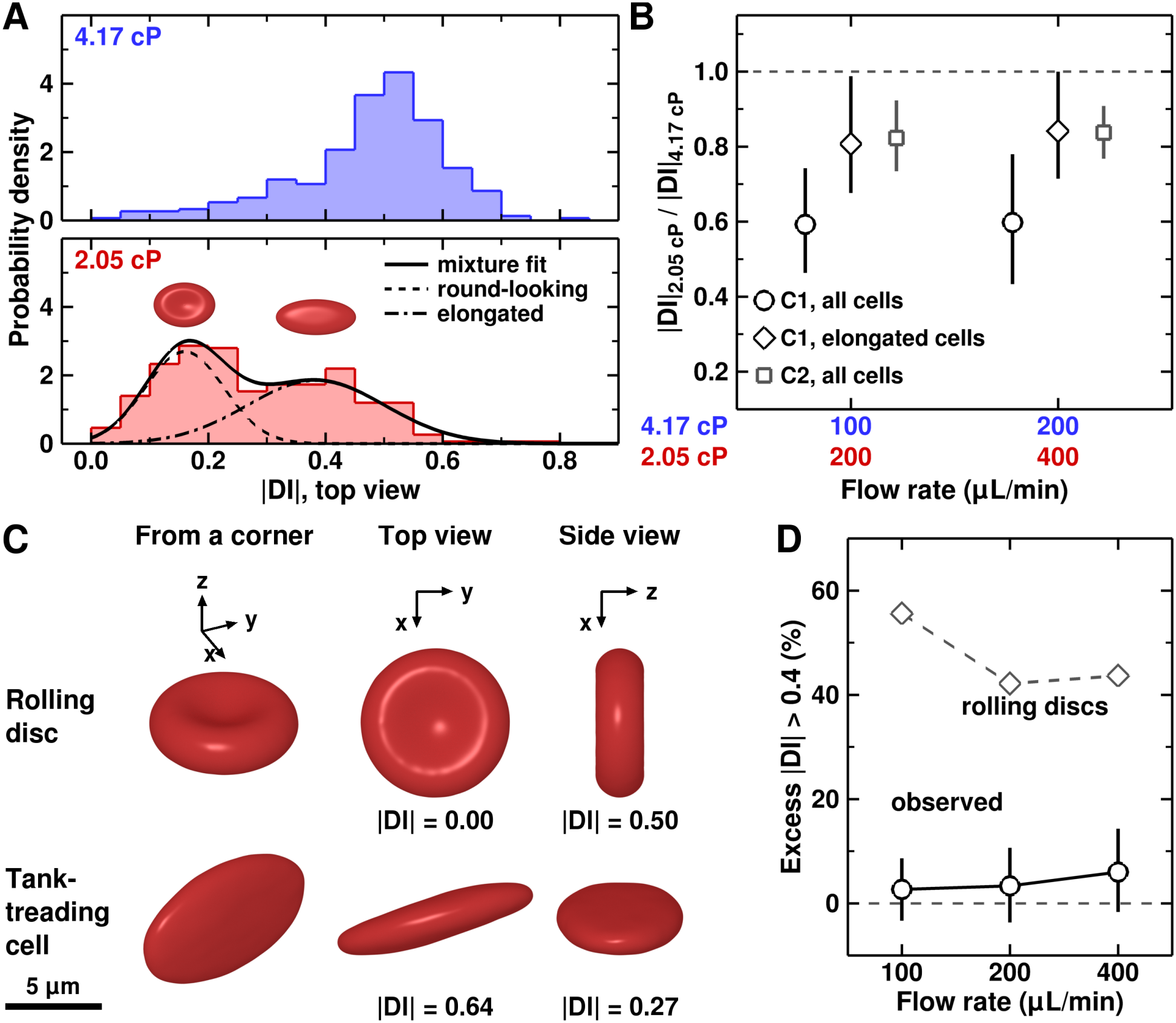
The shape of the effect and the round-looking cells of C1. (**A**) |DI| in C1 for the first matched-stress pair (4.17 cP at 100 and 2.05 cP at 200 μL min^−1^), with the two-component Gaussian mixture of the 2.05 cP cells at the mean round-looking share, 0.46. Above the two components, the RBC model is shown stretched in its plane until its top view has the mean |DI| of each component, 0.16 and 0.38, for illustration. (**B**) Ratio of |DI| in the matched-stress pairs for all C1 cells, the elongated component of C1 over the 4.17 cP mean, and all C2 cells. (**C**) The rolling-disc test: a disc rolling with its normal along the vorticity and a tank-treading cell, in the axes of C1, where the flow runs nearly along *y* and the vorticity along *z*. Each cell is seen from a corner and in the two views of C1, the top view along *z* and the side view along *y*. DPD membranes for illustration: the rest shape and the cell of Fig. 2C, turned and mirrored to match C1. (**D**) Excess fraction of side-view cells with |DI| > 0.4 in C1, 2.05 cP over 4.17 cP, observed and expected if every round-looking top-view cell were a rolling disc seen edge-on. Horizontal dashed lines mark no effect; intervals are 95% confidence intervals. In (A), (B) and (D) each condition comprises 300 cells from six experiments.

If the round-looking cells form a separate state, the mixture splits the matched-stress ratio of C1 into two parts (Fig. 4B). The elongated component at 2.05 cP is 0.81 [0.68, 0.99] and 0.84 [0.71, 1.00] times the 4.17 cP mean, consistent with the factor of C2 (0.82 and 0.84). With Beta components it is 0.84 and 0.87 times. The round-looking cells, 46 and 47% of the 2.05 cP cells in the two pairs, account for the remainder, 53% [28, 96] and 61% [37, 100] of the reduction. The intervals come from a bootstrap over experiments in which the mixture is refitted. The second pair is the weaker case, since at 400 μL min^−1^ the mixture is not the preferred Gaussian model. In this reading the larger effect in shear comes from round-looking cells that appear only in shear and only in the less viscous medium. In the other, the C1 distribution at 2.05 cP is one population shifted toward round shapes, by an amount that depends on the sample.

Two explanations are possible for the round-looking cells. The cells may roll, so that their disc faces the camera, or they may be less deformed for a reason specific to the sample. Rolling is unlikely. In the original study the cells in both windows were ellipsoidal, without folding or wrinkling, and teardrop shapes appeared only in a small zone outside the windows where stretched cells relax (40). At 10 μL min^−1^, a tenth of the lowest flow rate here, the cells in C1 looked highly extended in the top view and tank-treaded (40), whereas a rolling disc would look round. In steady shear, red cells roll only at shear rates far below those of C1 (28, 31) (text S5). The data allow further tests (Fig. 4, C and D, and fig. S7C).

The side view shows that the round-looking cells are not rolling discs. The top view sees the shear plane of C1 along the vorticity. A rolling cell, whose disc normal points along the vorticity, faces the camera and looks round, whereas tank-treading and tumbling cells are seen edge-on and look elongated (Fig. 4C). The side view looks along *y*, across the width of the channel (Materials and Methods). In the mid-plane the vorticity of the corner flow is along *z*, so the side view sees the cells of C1 perpendicular to it and a rolling disc edge-on. For a disc 8 μm across and 2–2.5 μm thick, |DI| = 0.5–0.6. If the round-looking cells rolled, the fraction of side-view cells with |DI| > 0.4 at 2.05 cP would exceed that at 4.17 cP, *f*_4.17_, by *p*_L_(1 *− f*_4.17_). That is an excess of 0.56, 0.42 and 0.44 at 100, 200 and 400 μL min^−1^. The observed excess is 0.03 [−0.03, 0.09], 0.03 [−0.04, 0.11] and 0.06 [−0.02, 0.14] (Fig. 4D). Per experiment, *p*_L_ does not predict the side-view fraction either (Spearman 0.18, *n* = 18, *p* = 0.48).

The angles test whether the round-looking cells form a population in a different orbit. A round outline has an ill-defined axis. If the round-looking cells were otherwise like the elongated ones, experiments with a larger *p*_L_ would show more scattered angles but the same mean axis. A population in a different orbit would instead move the mean axis. Within each flow rate, the alignment *R* of the angles of an experiment (the mean resultant length, 1 when all cells are parallel) falls as *p*_L_ rises (Spearman −0.68, permutation *p* = 0.007; fig. S7C). The experiment-mean |DI| rises with *R* (+0.64, *p* = 0.011).

The mean axis of an experiment does not depend on *p*_L_. Fitted with one intercept per flow rate, the slope is +3.3° [−2.7, 10.0] per unit *p*_L_. Extrapolated to an experiment without round-looking cells, the axis is −63°, −67° and −61° at 100, 200 and 400 μL min^−1^, still beyond the 4.17 cP axes (−57° to −56°). The round-looking cells differ only in having less well defined axes, and the turn of the axis described in the next section is carried by all cells. In the other three combinations of medium and window, neither correlation is significant (within-flow-rate permutation *p ≥* 0.28).

The share *p*_L_ is a property of the sample. It is lowest on average in experiment 3 (0.09–0.14) and highest in experiment 1 (0.81–0.91). The experiments largely keep their order at the three flow rates (fig. S7D), with Spearman correlations of 0.71–0.89 for *p*_L_ and 0.89–0.94 for the experiment means. The variability between experiments in C1 at 2.05 cP is therefore mainly a variation in the share of round-looking cells. It has no counterpart in C2, where the effects of the experiments, averaged over the flow rates, lie within *±*0.02, against −0.09 to +0.11 in C1.

The excess of round-looking cells at 2.05 cP is not carried by a few donors. With the three flow rates pooled, every 2.05 cP experiment has 13–65% of its cells below |DI| = 0.2, and every 4.17 cP experiment 0–13%. An exact permutation test over the 924 splits of the twelve experiments gives *p* = 0.004. Because the window position and the imaging plane were the same in every experiment, these differences do not come from the imaging.

### In shear, the imaged cells lie closer to the flow

The angle of the major axis is recorded separately from DI and gives a second, independent measure of how the cells respond. We express it as the lag of the cell axis behind the stretching axis of the window, the principal axis of the in-plane strain rate in the original mid-plane fields (Table 1 and Fig. 5A). This removes the small differences in flow geometry between conditions. In the shear-dominated window C1 the cells of the less viscous medium lag more, so their axes lie closer to the flow.

**Fig. 5.**
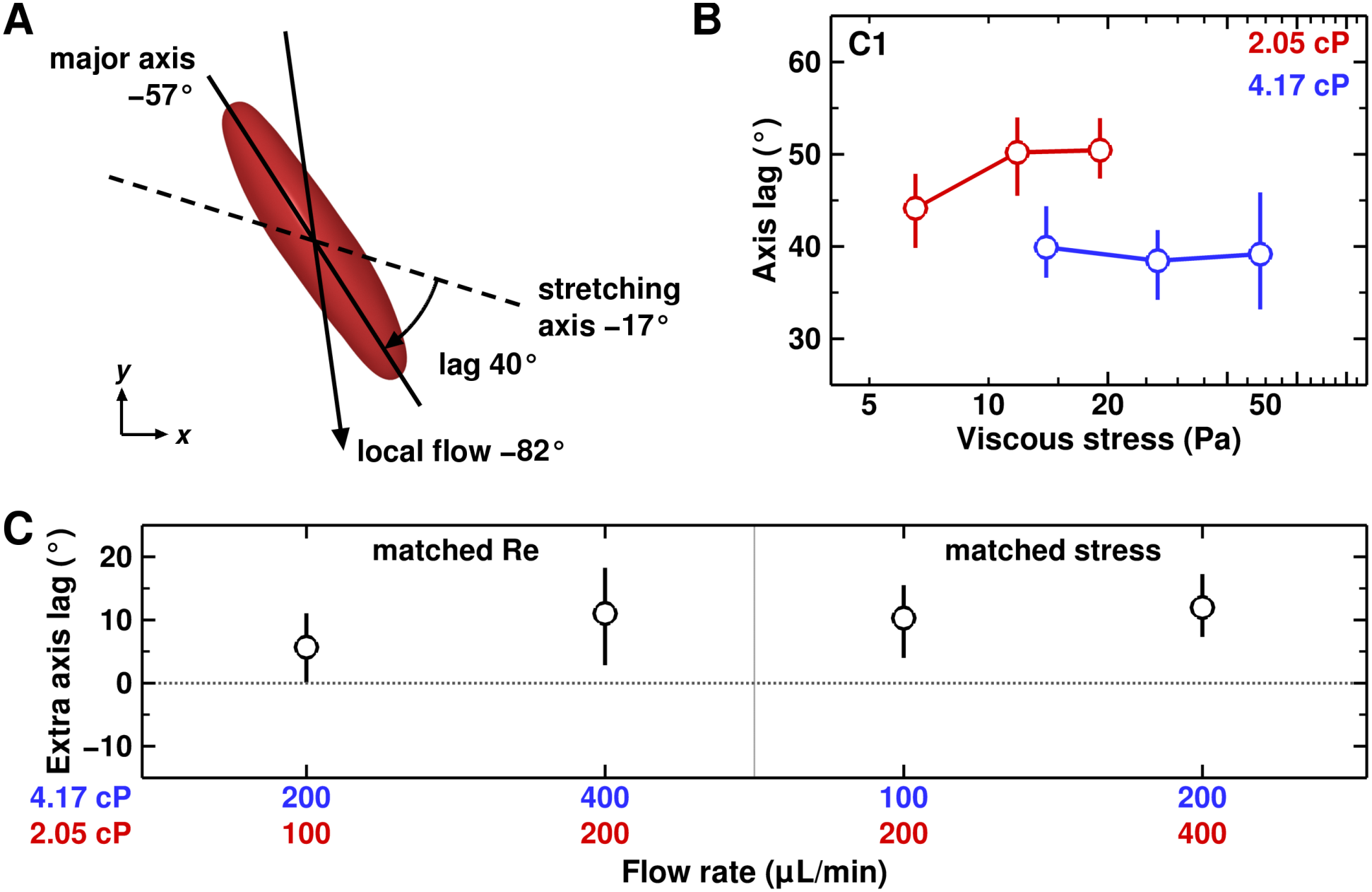
Orientation of the cells. (**A**) The angles in C1 (top view, 4.17 cP, 100 μL min^−1^): the stretching axis of the window (dashed), the local flow direction (arrow) and the major axis of the cells, whose angle behind the stretching axis is the lag. The DPD cell is turned to the measured axis for illustration and is not a simulation of the experiment. (**B**) Lag of the axial-mean major axis behind the stretching axis of window C1 against the window-mean viscous stress, with 95% hierarchical-bootstrap intervals, for 4.17 cP (blue) and 2.05 cP (red); within each medium the flow rate rises with the stress (100, 200 and 400 μL min^−1^). (**C**) Extra lag at 2.05 cP in C1 in the two matched-Reynolds and the two matched-stress pairs (flow rates under the axis), corrected for the difference between the stretching axes of the two conditions, with 95% intervals; fig. S9B gives C2. In the pair 200 : 400 the stretching axes differ by 8.4° and the flow directions by 6.5° in the opposite sense (see text). In (B) and (C) each condition comprises 300 cells from six experiments.

In C1 the 4.17 cP cells lag the stretching axis by 38.5–39.9° at the three flow rates, and the 2.05 cP cells by 44.2–50.4° (Fig. 5B). The alignment is lower at 2.05 cP (*R* = 0.70–0.77 against 0.89– 0.90), in line with the wider angle distributions that the original study found in this medium (40). These are axial means. Arithmetic means, as used in the original study (40, 45), give the two media in the opposite order, because 8–13% of the 2.05 cP cells have a positive angle (text S1). The cell axis lies between the stretching axis and the local flow direction, 18–30° from the latter, as for a tank-treading cell inclined in shear. A larger lag therefore means an axis closer to the flow.

The most direct comparison is within the matched-Reynolds pairs, whose members have stretching axes and flow directions that agree within 0.2°. There the 2.05 cP cells lag more, by 5.7° [0.1, 11.1] and 11.0° [2.8, 18.3] (Fig. 5C). They lag more by 8.4° [2.4, 13.9] on average over the two pairs, with the experiments of a medium resampled jointly for its two flow rates. In the first matched-stress pair (100 : 200) the stretching axes agree within 1°, and the 2.05 cP cells lag by 10.3° [4.0, 15.5] more, which puts them 6.7° closer to the flow. In the second (200 : 400) the corner flow at Re = 35 turns the stretching axis and the flow direction of the 2.05 cP condition in opposite senses (+8.4° and −6.5°). The shift is then +12.0° [7.3, 17.3] from the stretching axis but 2.9° further from the flow, and we draw no conclusion from this pair.

The difference in stress does not explain the shift. Within one medium a higher stress leaves the lag unchanged (4.17 cP: 39.9, 38.5 and 39.2°) or raises it (2.05 cP: 44.2, 50.2 and 50.4°). The fourfold lower stress of the 2.05 cP cells in the matched-Reynolds pairs would by itself leave their lag unchanged or reduce it, yet they lag more.

Droplet models turn the axis the other way, or hardly at all. In steady simple shear the Maffettone–Minale (MM) model (23) gives tan 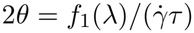 for the angle *θ* between the major axis and the flow, independently of *f*_2_ (Eq. 2 in Materials and Methods). The axis turns toward the flow as the capillary number 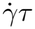 rises and as *λ* rises, since *f*_1_ decreases with *λ*. In a matched-Reynolds pair the capillary number of the 2.05 cP member is 4.1 times smaller, while *f*_1_ is only 0.65 times as large, so a droplet in the less viscous medium turns away from the flow. Along the reconstructed pathlines (see the next section), the shift in the two matched-Reynolds pairs is −4.9° and −0.3° with the MM closure. With the closure of Palahnuk et al. (24) it is −0.5° and +1.5°, against +5.7° and +11.0° observed. In the first matched-stress pair the two closures give −0.8° and −2.7°, against +10.3° observed.

A model with a membrane gives the observed sign. In the model of Keller and Skalak (26), a tank-treading ellipsoid of given shape takes an inclination that does not depend on the shear rate and falls as *λ* rises. Membrane dissipation acts in the same sense. Measurements in steady shear agree in sign with the observed shift. The maximum inclination of tank-treading cells to the flow rose from 9 to 19° as the suspending viscosity rose from 10.7 to 104 cP (32). Cells in a less viscous medium thus lie closer to the flow. Those media were 2.6–51 times more viscous than ours, and the flow was simple shear. The stretching axis of C1, by contrast, lies 65–80° from the flow direction, so only the sign can be compared.

Migration could also contribute to the shift: the more deformed cells of the 4.17 cP medium may move away from the wall and so meet slightly lower velocity gradients. The authors of the original study consider this possible but not necessarily dominant (45). We estimated how large a difference in position this would require. In the mid-plane of the four matched-Reynolds conditions, the stretching axis turns by 0.54–1.92° and the flow direction by 0.16–0.43° per micrometer of distance from the step face. Depth matters little: between pathlines 0.5 and 8.5 μm below the mid-plane both change by less than 1°.

If the cell axis turned with the local stretching axis, a difference of 4–15 μm in the mean distance from the step face would produce the mean extra lag of 8.4°. If it turned with the local flow direction, 20–51 μm would be needed, in a window 40 μm wide. The sign agrees: farther from the step face the stretching axis is turned counter-clockwise, so cells there lag less, as the 4.17 cP cells do. The medium thus changes the orientation of the imaged cells, either through the dynamics of the cells or through their position in the window.

In the extension-dominated window C2 the cells lag the stretching axis by 3–12° (fig. S9A), and the alignment is again lower at 2.05 cP (*R* = 0.62–0.80 against 0.86–0.93). The pairs, however, disagree, so we draw no conclusion on the orientation in C2. The extra lag is +8.4° [0.7, 15.5] and −1.1° [−8.8, 7.0] at matched stress, and +1.4° [−6.2, 10.3] and +3.2° [−3.7, 10.3] at matched Reynolds number (fig. S9B).

### Droplet closures reproduce only the extensional matched-stress ratio

In the MM model a deformable particle is described by a shape tensor that evolves along the pathline (Eq. 2 in Materials and Methods). A version of the model with an added tank-treading term is used in hemolysis prediction (17). Palahnuk et al. (24) applied the model with a modified closure to the present geometry. We integrated it along the reconstructed pathlines with two closures (Materials and Methods). The first is the MM closure, with a relaxation time proportional to *μ* and fitted to the three C2 means at 4.17 cP. The second is the modified closure of Palahnuk et al. (24), with their parameters.

Fig. 6 and table S3 compare the two closures with the data. Both reproduce the C2 matched-stress ratio. MM gives 0.85 in both pairs, the modified closure 0.85 and 0.82, and the experiment 0.82 and 0.84. This agreement follows mostly from dimensional analysis rather than from the closure itself. With *τ ∝ μ* and an identical dimensionless history, the two members of a matched-stress pair differ only in *λ*, and the *λ* dependence of *f*_1_ and *f*_2_ happens to be of the right size.

**Fig. 6.**
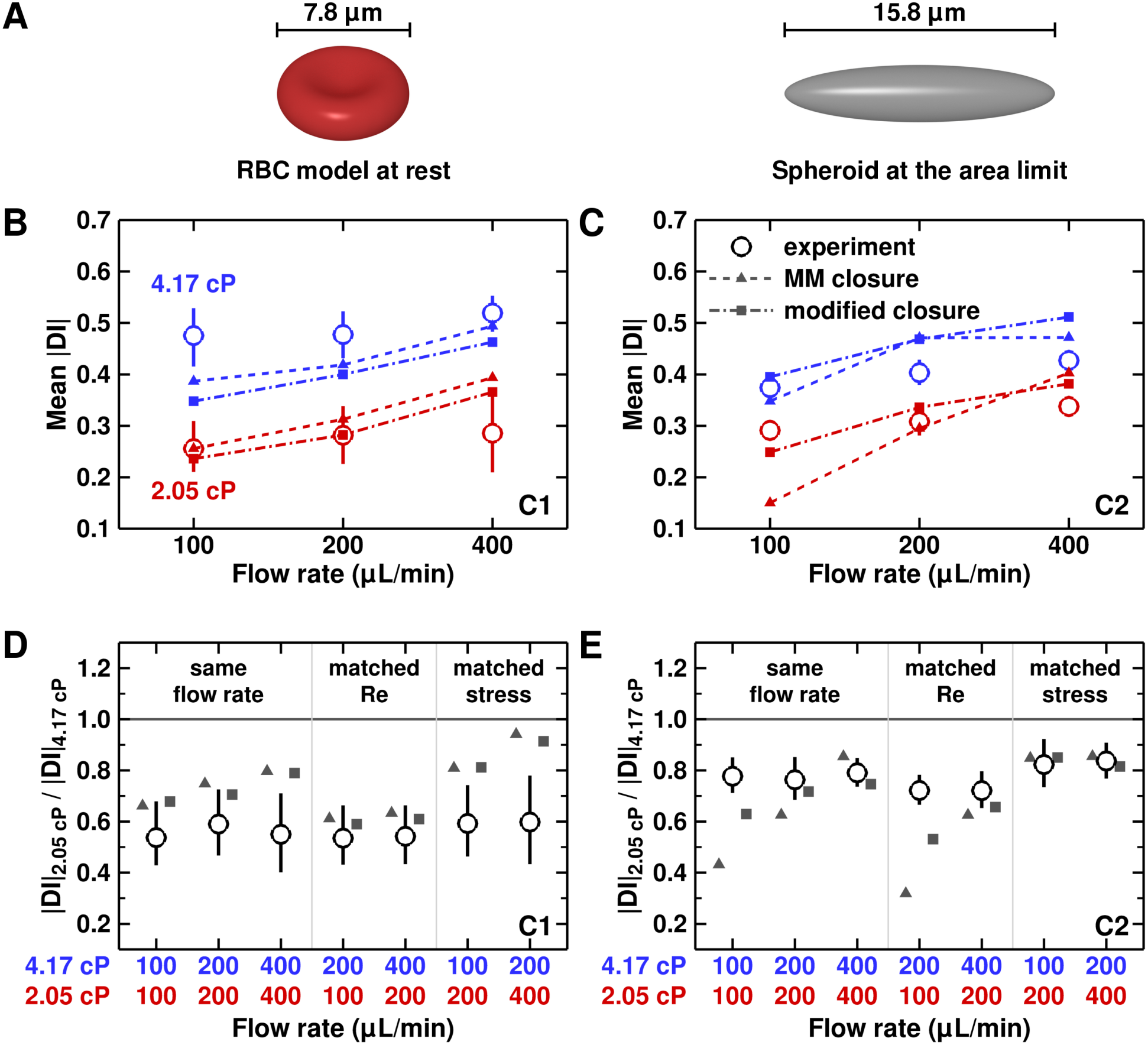
Droplet closures against the experiment. (**A**) Shapes to scale, both with the volume of the cell, with their length along the long axis: the rest shape of the RBC model of our previous work (132.9 μm^2^, 92.5 μm^3^) and the prolate spheroid with the same area, which sets the area limit of the fits. (**B** and **C**) Mean |DI| against flow rate at 4.17 cP (blue) and 2.05 cP (red), in C1 (B) and C2 (C): experiment (open circles, 95% intervals) and the two closures along the reconstructed mid-plane pathlines, the MM closure (dashed lines, triangles) and the modified closure of Palahnuk et al. (24) (dash-dotted lines, squares). (**D** and **E**) Ratio of |DI|, 2.05 cP over 4.17 cP, for the same-flow-rate, matched-Reynolds and matched-stress pairs, whose flow rates are given under the axis, in C1 (D) and C2 (E): experiment (open circles, 95% intervals), MM closure (gray triangles, left) and modified closure (gray squares, right). The gray line marks no effect. In (B) to (E) each condition comprises 300 cells from six experiments.

Neither closure reproduces the weak dependence on the capillary number. A fourfold increase in flow rate raises the model |DI| in C2 by 36% and 168% (MM) or 29% and 54% (modified closure), against 14% and 16% in the experiment. The same-flow-rate and matched-Reynolds ratios in C2 are therefore 0.32–0.85 in the models against 0.72–0.79 in the data. In the shear-dominated window C1 the matched-stress ratio is 0.81–0.94 in the models against 0.59–0.60 in the data, and |DI| at 4.17 cP is underpredicted (0.35–0.49 against 0.48–0.52). The model angles agree with the data in C1 at 4.17 cP (within 3.3°) and exceed them by 6–16° in C2, where the model lies 3–4° beyond the stretching axis. Averaging over pathlines at the three depths lowers the model |DI| in C2 by up to 45%, which shows how sensitive the prediction is to the depth of the cells. The top view images cells at the mid-plane (Materials and Methods).

Both closures ignore the membrane viscosity, which adds a dissipation of its own, separate from those of the cytosol and the medium (46, 47). In text S6 we represent it by a constant added to the relaxation time and fit the MM closure without letting the droplet’s area exceed the membrane area of our RBC model (2, 7, 48, 49). The data do not identify the constant, but they fix the magnitude of the relaxation time. A relaxation time *T* = *τ/f*_1_ (text S6) of 1.9–2.7 ms, two to three times that of the MM closure, reproduces the mid-plane C2 data when a common scale factor is fitted as well. No fit that stays within the area limit reproduces C1. Only relaxation times so long that the droplet deforms almost like the surrounding fluid bring the C1 matched-stress ratios into their intervals, at the cost of major axes of 28–32 μm, about twice the 15.8 μm of the spheroid at the area limit (Fig. 6A). The C1 data thus call for a deformation that is reached quickly and stops at a finite value. In a cell the finite membrane area sets such a value, whereas in the MM closure only a relaxation time limits the deformation.

## Discussion

At the same viscous stress, and in the extension-dominated window at the same dimensionless flow history, red cells in a 2.05 cP medium are less deformed than in a 4.17 cP medium. The medium multiplies the deformation by a factor that does not depend on the stress. The stress exponent is small, about 0.1, and the same in both media, and the factor is 0.83 in extension and 0.60 in shear. The effect remains in every re-estimate, and the other differences between the media are too small to produce it or act against it. In shear the medium also changes the orientation of the imaged cells. For stress-based damage models this means that, at equal stress, the deformation differs by 17% in extension and 40% in shear between two media within the viscosity range used in device tests, a difference that no function of the stress alone can represent.

The sign agrees with steady shear, where the effect has long been known. At 150 Pa, cells hardly deformed at 3 cP but almost maximally at 13 cP (38). At higher viscosities the deformation collapses on 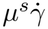 *∝ μ*^*s−*1^*S*, with *s* = 1.5 at 10.8 to 34.8 cP (3), 1.79 and 2.34 for young and old cells (37), and *s* above 1 below 70 cP and rising as the viscosity falls (39). Under Eq. 1, such a collapse requires *R*_*S*_ = (2.05/4.17)^(*s−*1)*n*^. This gives *s* = 3.6 [2.3, 6.4] in C2, above the 1.5 to 2.3 found at those higher viscosities. In C1, where *n* is smaller and less certain, *s* = 9 [4, 61]. This interval is taken on 1/(*s −* 1), which remains finite for the 0.8% of replicates with *n ≤* 0. The flows differ, steady simple shear there and a transient mixture of shear and extension here, so only the sign and the trend can be compared. The viscosity of suspensions shows the same effect. At 45% hematocrit and a given shear stress, the relative viscosity fell as dextran raised the medium viscosity from that of buffer to 38.8 cP (30). The authors traced this to the viscosity contrast, which set whether the cells took multilobed shapes or tank-treaded as elongated ellipsoids.

The result in extension differs from that of Faghih and Sharp (15). At the end of a hyperbolic contraction, their media of 1, 4.2 and 11 cP gave one curve of aspect ratio against the axial extensional stress 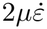. The stresses are comparable, since their 1 cP points, at 0.90–3.32 Pa, lie within the range of C2 on that measure, 0.86–7.10 Pa. Three differences may matter. Their cells were imaged while stretched along the flow, whereas the C2 cells are compressed along it and stretched across it in the jet. Their blood came from two blood-bank samples that were 28 days old, whereas Palahnuk et al. (40) drew blood from volunteers and used it within 6 h of the draw. At a similar viscosity and stress, their cells were also more elongated, with mean aspect ratios of 3.25–3.79 at 4.2 cP and 4.05–6.50 Pa, against 2.43–2.56 at 4.17 cP and 3.51–7.10 Pa in C2. The two data sets cannot tell which of these differences matters.

Dimensional analysis shows what the design can and cannot separate. For a given geometry and Reynolds number, the deformation of a cell along its pathline depends on the capillary number 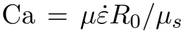, the viscosity contrast *λ* = *μ*_cyt_*/μ*, the dimensionless membrane viscosity Λ_*m*_ = *η*_*m*_/(*μR*_0_) and the dimensionless flow history. Here *R*_0_ is the cell radius, *μ*_*s*_ the membrane shear modulus and *η*_*m*_ the membrane surface viscosity. Changing the medium from 4.17 to 2.05 cP at fixed stress doubles both *λ* and Λ_*m*_ and multiplies the throat Reynolds number by four (Table 2). Inertia does not cause the effect, because the matched-Reynolds pairs, whose flows are the same in dimensionless form, show it in both windows. In C1 the separable law, which contains no Reynolds number, explains the difference between these pairs (0.54) and the matched-stress pairs (0.59–0.60) by the fourfold difference in stress within a matched-Reynolds pair.

Because *λ* and Λ_*m*_ both scale as 1*/μ*, no choice of media separates them. Separating them requires changing one while the other is held fixed, for example the cytosolic viscosity at a fixed medium, with cells of different hemoglobin concentration, or the membrane viscosity at a fixed cytosol. The design can, however, test whether the medium and the stress act as separate factors, and the data show that they do. Within the separable law, the drop of |DI| in a matched-Reynolds pair has two parts, the medium factor and the effect of the fourfold lower stress. The medium accounts for 57% [39, 73] of the observed logarithmic drop in C2 and 83% [59, 100] in C1, and the stress for the rest.

The effect is larger in shear than in extension. If the round-looking cells of C1 form a separate state, the elongated cells are reduced by a factor consistent with that of C2 (0.81 and 0.84 against 0.82 and 0.84), and the excess in shear comes from the round-looking cells alone.

The part of the effect that the two windows share points to internal dissipation, which the medium changes at fixed stress through *λ* and Λ_*m*_. The windows differ in how long the cells are deformed. In C2 the time after the throat, 0.6–2.6 ms, is comparable with the elastic time *μR*_0_*/μ*_*s*_, which is 2.8 ms at 4.17 cP and 1.4 ms at 2.05 cP for *R*_0_ = 4 μm and *μ*_*s*_ = 6 μN m^−1^ (42, 50). The ratio of the two times is the same for both members of a matched-stress pair, 0.92 and 0.46 in the two pairs, so internal dissipation can act through the response time. C1 cells spend 3–7 ms above 10^3^ s^−1^, or 1.2–4.9 elastic times. In shear a tank-treading cell dissipates energy continuously in its cytosol and membrane (26, 34, 46), and the viscous stresses of this motion resist the elongation together with the elastic ones (39). Direct observation supports tank-treading in C1. At 10 μL min^−1^, a bead bound to the membrane showed tank-treading of C1 cells in both media, and no cell tumbled in either window. The original study expects the absence of tumbling to hold at the higher flow rates as well but cautions that the tank-treading may not (40).

For the round-looking cells, the observations at a low flow rate and the side view argue against rolling, and the orientation analysis argues against a population in a different orbit. Their share is a property of the sample. A difference in the viscosity contrast between cells would fit such a property, one that acts only at 2.05 cP and only in shear (text S5). Below 25 cP the tank-treading threshold depends on the cellular viscosities (33). The cytosolic viscosity varies with the hemoglobin concentration and rises with cell age (3, 50). In rheoscopes most old cells tumbled while young cells took a stable orientation and deformed (37), and dense cells deformed less (11). In microchannels, too, cells in the same flow take a broad distribution of states (51). Per-donor red-cell indices would test a difference in the viscosity contrast between samples.

The droplet closures, including the one that Palahnuk et al. (24) calibrated on RBC data, reproduce only the matched-stress ratio in extension, which follows mostly from dimensional analysis. That closure speeds up the relaxation as the cell elongates. Its |DI| therefore saturates at about 0.6 as in cells (24). Below that level the measured deformation already depends only weakly on the capillary number. In C2 the mean |DI| is 0.29–0.43. A fourfold flow rate raises it by 14% and 16% and that of the closure by 29% and 54%. Neither closure reproduces the factor in shear. They also miss the sample-dependent share of round-looking cells and, if it reflects the dynamics of the cells, the orientation shift in the matched-Reynolds pairs. These observations can distinguish between models of the cell, cell-resolved ones included, whereas the viscosity effect at equal flow rate cannot.

Particle models are widely used for blood cells (52–55), soft matter (56) and collective motion (57). For the red cell they represent the membrane and its spectrin network (58–60), can give the membrane, the cytosol and the medium separate viscosities (47), and have been used to change one property of the cell at a time (8). In axons the spectrin–actin skeleton is periodic, and models show that it leads to sodium nanodomains (61). A model of the red cell in which the two viscosities are changed one at a time would separate *λ* from Λ_*m*_, once validated against independent measurements. Such a model could also be used to infer membrane properties from a measured deformation index, provided that the inference includes the viscosity of the medium and the type of flow, not only the stress. A closure learned from data, such as a neural operator (62) or a physics-informed network (63), would have to pass the same tests. Physics-informed networks have already been combined with particle simulations of red cells to infer model parameters (9). The result also bears on the spleen, where red cells squeeze through interendothelial slits (1).

Flow through a slit is driven by pressure (fig. S1). At a fixed pressure gradient the viscous stress in the flow does not depend on the viscosity of the medium, so a slit driven that way compares media at matched stress. In simulations of such slits, the critical pressure gradient for passage was set by the sphericity of the cell rather than by its elasticity (2). In the same simulations, the time the cell spent at the slit, which also matters for filtration, depended on its mechanics. A quasistatic threshold set by shape should not depend on the medium. The approach to the slit and the transit are dynamic, and here the medium changed how far cells deformed at a given stress. If the medium carried all the dissipation, the transit time at a fixed pressure gradient would scale with the viscosity of the medium. Transit times measured in media of different viscosity, in microfluidic slits or with a cell model that reproduces the medium factor, would show whether it does.

This study has limitations. The data come from one geometry. We followed pathlines spread uniformly over the windows and took the fluid properties as reported and Newtonian. The viscosity contrast rests on the 6 cP cytosol assumed in the original study. The sign of the osmolality confounder is taken from ektacytometry in a much more viscous medium, and its size is not bounded. The pathlines are those of the single-phase flow, without the perturbation of the flow by the cell or lateral migration. Migration that differs between the media could produce the orientation shift in C1. The near-wall C1 histories are sensitive to where the pathlines start, so their contraction strains are indicative only.

## Materials and Methods

### Data set

The experiments are described in Palahnuk et al. (40). We summarize here what is needed to interpret the per-cell data. The per-cell data are given in data S1. The mid-plane velocity-gradient fields are analyzed in Fig. 3 of Palahnuk et al. (40). Both are publicly deposited (data availability statement). Blood was collected from healthy adult volunteers who provided informed consent under a protocol approved by the Penn State Institutional Review Board (protocol 00025227) and was used within 6 h of the draw. The RBCs were isolated from the plasma and, without washing, suspended at 0.5% hematocrit in Hanks’ balanced salt solution with 1 wt% human serum albumin and 13.5 or 6.5 wt% dextran (40 kDa). The two media have viscosities of 4.17 and 2.05 cP and densities of 1010 and 1000 kg/m^3^. The experiments were run at room temperature. The channel is 35 μm deep. It narrows hyperbolically from a 2000 μm wide inlet to a 150 μm wide throat over 1600 μm and then expands suddenly back to 2000 μm (Fig. 2A and fig. S2).

Cells were imaged with a 3 μs exposure in two windows on one side of the expansion (Fig. 2B and fig. S2B). With *x* = 0 at the expansion plane, *y* = 0 on the centerline and *z* = 0 at the bottom wall, window C1 (*x* ∈ [0, 40], *y* ∈ [−193, −75] μm) lies next to the corner and window C2 (*x* ∈ [150, 317], *y* ∈ [−311, −193] μm) in the expanding jet. The top view (plane 1 of the original study) looks along *z* and is focused on the mid-depth plane *z* = 17.5 μm with a 60 × objective, whose depth of field below 1 μm limits it to cells at the mid-plane. The side view (plane 2) looks along *y* through a 40 × objective with a depth of field of 0.5–2 μm. For the side view the channel was turned by 90°, so that its width is normal to the microscope stage. The focus was moved across the width by 59 μm for C1 and 177 μm for C2 from the corner of the expansion (40, Fig. 1C), which places both focal planes at the window centers (fig. S2). The windows, their positions and the imaging planes were the same in every experiment.

An ellipse was fitted to each cell, giving the deformation index DI = (*a − b*)/(*a* + *b*), with *a* the axis closest to the flow direction, and the orientation angle *θ* between the major axis (leading edge) of the cell and the horizontal of the image, from −90° to +90°, so that both its sign and its size matter (40) (Fig. 2C). The per-cell data (data S1) give DI in both planes and the angle in the top view for 12 conditions (two windows, two viscosities, three flow rates), each with 300 cells per plane from six independent donors, 50 cells per donor experiment.

Before computing any statistic we checked the conventions of the per-cell data against the flow field (text S1). In the top view DI is positive for every C1 cell and negative for every C2 cell, so we use |DI| throughout. Angles are averaged as axial quantities. Each condition holds six experiments of 50 cells, with blood from six donors. DI and angle are recorded separately, so DI and orientation are compared through experiment means.

### Statistics

Unless stated otherwise, confidence intervals are 95% intervals from a hierarchical bootstrap that resamples experiments and then cells within experiments (64). Effects are formed from experiment means. Flow-rate effects use a paired bootstrap over experiments. Viscosity and region effects treat the two conditions as independent. Angles are averaged axially.

### Flow measures

We use three measures computed from the in-plane strain-rate tensor **E** and the vorticity *ω* of the original mid-plane fields (OpenFOAM, *z* = 17.5 μm). The first is the principal in-plane strain rate 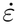. The second is the flow-type parameter 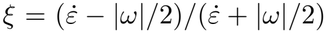, which is −1 for rotation, 0 for simple shear and +1 for planar extension. The third is a non-linearity index *D* |*∇***L**|/|**L**|, with *D* = 8 μm, which measures how much the velocity gradient **L** changes across one cell diameter. The stretching axis is the principal axis of the in-plane strain rate. Table 1 gives area-weighted window means of the strain rate and the flow type, the axial mean of the stretching axis and the median of the non-linearity index. It also gives the throat Reynolds number Re = *ρUD*_*h*_*/μ*, with *U* = *Q/*(150 × 35 μm^2^) and *D*_*h*_ = 56.8 μm the hydraulic diameter of the throat.

### Reconstruction of the flow

We solved the steady laminar Navier–Stokes equations in the channel with OpenFOAM v7 (simpleFoam, SIMPLEC, linear-upwind convection) (41). We used a quarter of the geometry (*y ≤* 0, *z ≤* 17.5 μm, symmetry planes), which the mirror symmetry of the original full-width solution justifies (median relative difference 3×10^−4^). The domain comprises an inlet section *x* ∈ [−4600, −1600] μm, the hyperbolic contraction, a rounded throat corner and an expansion section to *x* = 3000 μm. The corner radius, 10.1 μm, was fitted to the original sampling surface (residual below 0.01 μm). The flow rate was prescribed at the inlet and the pressure at the outlet. We used three block-structured meshes of 0.34, 1.42 and 4.19 million cells, with cell sizes near the throat corner of 0.85 × (1.6, 1.0, 0.7) μm.

In each window we placed 60 (C1) or 96 (C2) seeds on each of three planes, 0.5, 4.5 and 8.5 μm below the mid-plane. From each seed we integrated upstream toward the inlet and downstream to the outlet, recording position, time and the full 3 × 3 velocity gradient **L**. Every pathline reaches back through the throat. In C1, 0–11 of the 60 mid-plane seeds of a condition, all 4 μm from the step face, follow the contraction wall upstream and end on it before the entry of the contraction. The C1 contraction strains are medians over the other 49–60 seeds. All Lagrangian quantities use the medium mesh. Text S2 gives the verification against the original fields and the mesh study (fig. S3), and fig. S4 and table S1 the Lagrangian histories.

### Separable law

For each window we fitted log |DI| = log *K*_*m*_ + *n* log *S* to the six condition means by least squares (three parameters: one factor *K*_*m*_ per medium and one exponent *n*). The exponent of each medium alone is the slope of log |DI| on log *S* over its three flow rates. Intervals come from repeating the fit on hierarchical bootstrap replicates in which, as for the flow-rate effects, the experiments of a medium are drawn jointly for its three flow rates and those of the two media independently.

### Droplet closures

The MM model (23) describes a deformable particle by a positive-definite shape tensor **A** that evolves along the pathline as

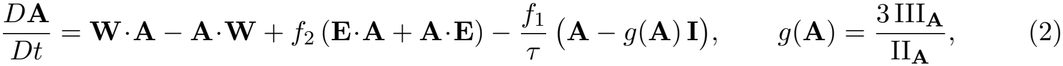

with *D***A***/Dt* = *∂***A***/∂t*+**u***·∇***A** the material derivative, **E** and **W** the symmetric and antisymmetric parts of the velocity gradient **L**, *τ* a relaxation time and *g* a term that conserves the volume, with II_**A**_ and III_**A**_ the second and third invariants of **A**. We write *L*_*ij*_ = *∂u*_*i*_/*∂x*_*j*_, as Maffettone and Minale (23) do. OpenFOAM stores the transpose, so we transposed its velocity gradient, which changes the sign of **W** but not that of **E** (24). We use *f*_1_(*λ*) = 40(*λ* + 1)/[(2*λ* + 3)(19*λ* + 16)] and *f*_2_(*λ*) = 5/(2*λ* + 3), the forms that recover the small-deformation limit. Maffettone and Minale (23) also proposed an *f*_2_ that grows with Ca, to fit large deformations of drops.

We integrated Eq. 2 along the reconstructed pathlines with a Strang splitting, in which the isotropic relaxation is solved exactly and the affine part with a matrix exponential. Integration starts from **A** = **I** at the inlet or 0.1 s upstream of the seed, whichever is later. The scheme reproduces the analytical simple-shear limit DI = tanh(^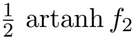^) to four digits, keeps a sphere spherical in pure rotation and conserves det **A**. DI and angle are taken from the *x*–*y* section of **A**, which is what the top view sees. We used two closures. The first is the MM closure above, with *τ ∝ μ* and a single constant, *τ* (4.17 cP) = 3.7 × 10^−4^ s, fitted to the three C2 means at 4.17 cP. The second is the closure of Palahnuk et al. (24), in which *f*_1_ gains a hyperbolic-tangent term in the largest eigenvalue of **A**, and *f*_2_ is rescaled and, as in the large-deformation version of Maffettone and Minale (23), grows with Ca. We use their parameters (viscosity contrast 1.44 and 3, *τ* = 8.34 × 10^−4^ and 4.0 × 10^−4^ s). Along our pathlines the largest eigenvalue of **A** reaches 2.0–6.6. The hyperbolic-tangent term (their large-deformation trigger) is therefore active. Their stability fail-safe (*f*_1_ = 1000 once that eigenvalue exceeds 250) is never needed.

### Illustrative cells

The cells in Fig. 1A are placed at random at the 0.5% hematocrit of the experiments. Each cell takes a top-view |DI| and angle drawn from the cells measured, in the condition of its half, in the window whose flow type matches the local flow (|DI| scaled to the local stress as *S*^0.1^), and a side-view |DI| drawn from the measured side views. The panel was rendered with Blender 4.4.

## Acknowledgments

Computations were performed on the Oscar cluster of the Center for Computation and Visualization, Brown University.

## Author contributions

Conceptualization: Z.C., G.E.K. Methodology: Z.C., H.P.P., N.A.T., K.B.M. Software: Z.C. Formal analysis: Z.C. Investigation: Z.C., H.P.P. Data curation: H.P.P. Resources: K.B.M. Visualization: Z.C. Writing—original draft: Z.C. Writing—review and editing: Z.C., H.P.P., N.A.T., K.B.M., G.E.K. Supervision: K.B.M., G.E.K. Funding acquisition: K.B.M., G.E.K.

## Data, code, and materials availability

All data needed to evaluate the conclusions in the paper are present in the paper and/or the Supplementary Materials. The per-cell deformation and orientation data are provided as data S1. The per-cell data and the six mid-plane velocity-gradient fields of the original study are deposited on Zenodo (DOI 10.5281/zenodo.24538845).

