## Supplementary Materials for "A stress-independent medium factor in red blood cell deformation in shear and extension"


**This PDF file includes:**
Supplementary Text S1 to S6
Figs. S1 to S9
Tables S1 to S3

**Other Supplementary Material for this manuscript includes the following:**
Data S1

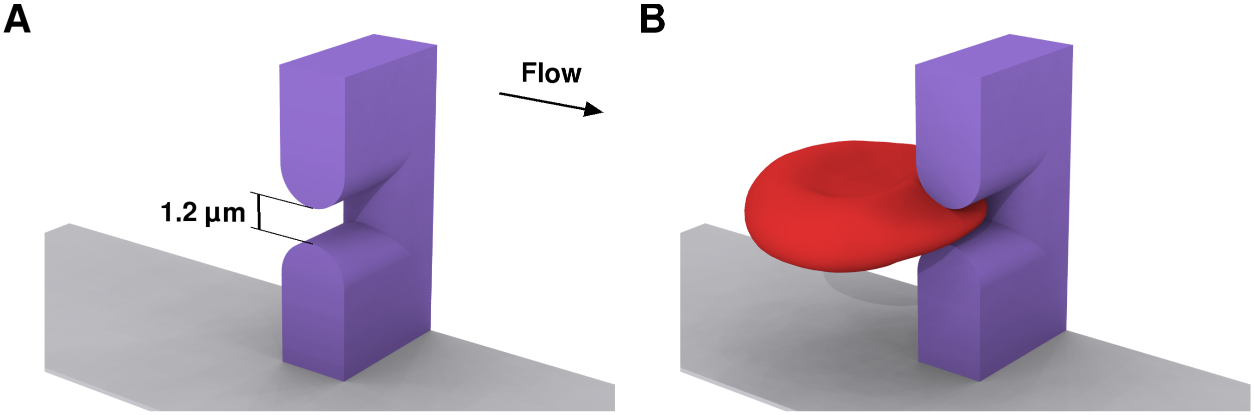



**Fig. S1. A red cell at an interendothelial slit.** As in the slit simulations of Chai et al. (2), the slit runs through a 2.5 µm thick wall, and its four edges are rounded with a radius of 1.25 µm, so that the opening narrows from $7.5 \times 3.7$ µm at the faces of the wall to $5.0 \times 1.2$ µm (width by height) in its middle. The wall spans a channel with a cross-section of $10 \times 10$ µm; the flow along $x$ is driven by a pressure drop over the 30 µm long periodic channel. (**A**) The wall in perspective from downstream, cut through the middle of the slit; only its far half is drawn. The lower wall of the channel is gray; the other walls are not drawn. (**B**) A cell entering the slit in a simulation, seen from the same direction (medium of 2.05 cP, pressure drop of 7.33 Pa); it illustrates the geometry only. Both panels were rendered with OVITO (65).

### Supplementary Text

#### Text S1. Conventions of the per-cell data

We checked the conventions of the per-cell data (data S1) against the flow field before computing any statistic.

The sign of the top-view DI is the same for all cells of a window. DI is computed for each cell from the axis closest to the flow direction, $a$, and the other axis, $b$, and is positive when $a > b$ (40, Fig. 2A). All 1800 C1 cells have $\mathrm{DI} > 0$ and all 1800 C2 cells have $\mathrm{DI} < 0$. The cells are stretched along the flow in C1 and compressed along it in C2, so we use $|\mathrm{DI}|$ throughout. The angles run from $-90^\circ$ to $+90^\circ$, as in the original study, and are averaged as axial quantities. The choice matters in C1, where the cells lie at a steep angle. There 8–13% of the 2.05 cP cells and 1–2% of the 4.17 cP cells have a positive angle. An arithmetic mean counts them as far from the other cells, although $+90^\circ$ and $-90^\circ$ describe the same axis. The arithmetic means, as used in the original study (40, 45), are therefore smaller in magnitude at 2.05 cP ($-46^\circ$ to $-48^\circ$) than at 4.17 cP ($-53^\circ$ to $-55^\circ$), whereas the axial means are larger (table S2). The medians keep the order of the axial means at every flow rate ($-60^\circ$, $-65^\circ$ and $-57^\circ$ at 2.05 cP against $-57^\circ$, $-57^\circ$ and $-56^\circ$ at 4.17 cP).

Each condition holds six experiments of fifty cells, one donor each.

DI and angle are recorded separately, so we form no joint DI–angle distribution and compare the two through experiment means (main text).

#### Text S2. Verification of the flow reconstruction

Fig. S3A shows the flow type of the original mid-plane fields in the six conditions. The setup of the reconstruction is given in Materials and Methods. The window-averaged strain rates of the medium mesh agree with the original mid-plane fields to within 1.1% in C1 and 0.5% in C2 (fig. S3B). The flow type agrees within 0.01 and the stretching axes within $0.2^\circ$, except at the highest Reynolds number in C1 ($-9.7^\circ$ against $-9.0^\circ$). The point-wise median relative difference of the in-plane

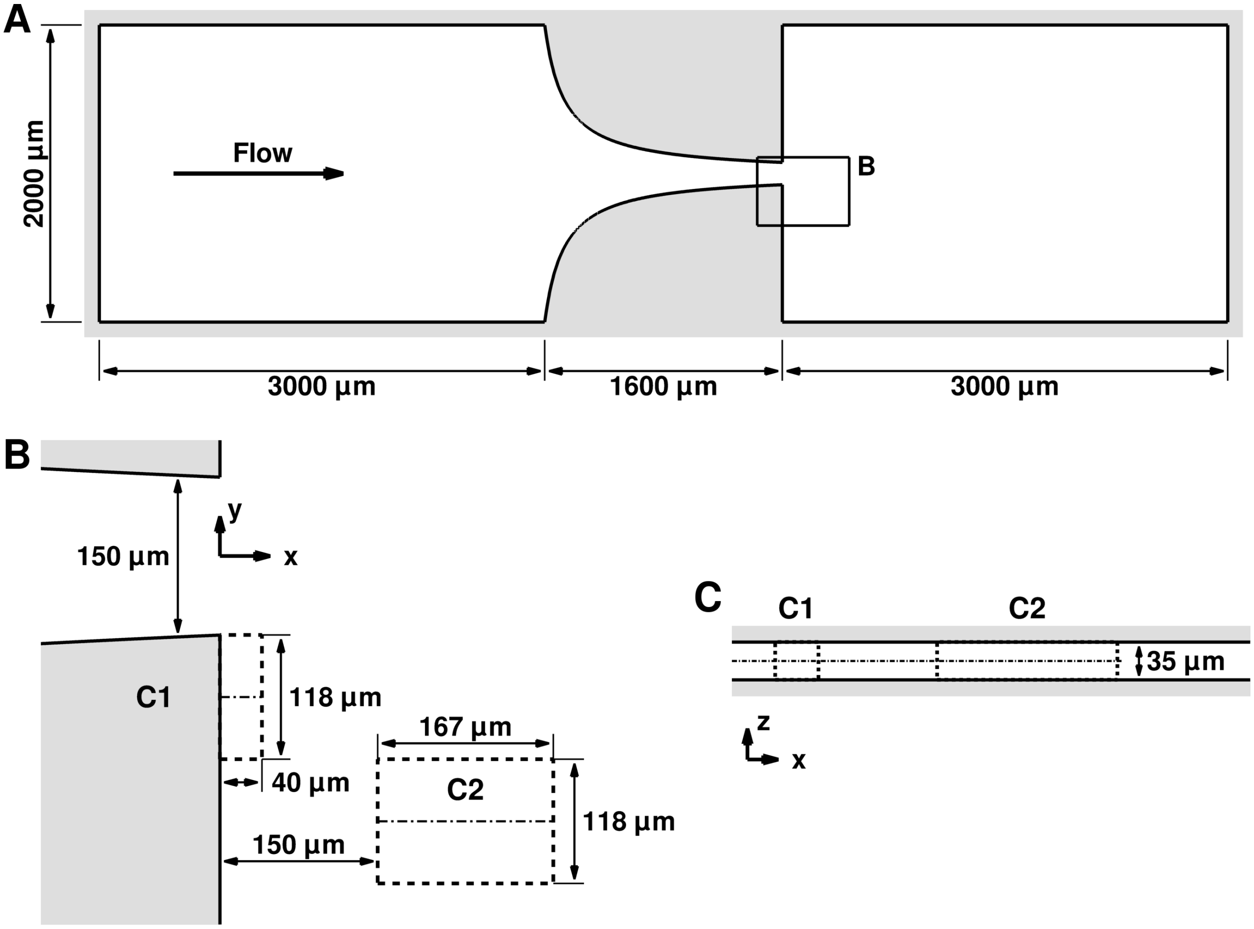


**Fig. S2. The channel and the imaging windows of Palahnuk et al. (40), to scale.** (**A**) Top view: inlet and outlet sections 3000 µm long and 2000 µm wide, joined by a hyperbolic contraction 1600 µm long to a 150 µm wide throat, which expands suddenly; the box marks (B). (**B**) The expansion corner with windows C1 and C2 (dashed) and the focal planes of the side view (dash-dotted); axes as in Materials and Methods. (**C**) Side view along $y$: the channel is 35 µm deep, and the top view is focused on the mid-depth plane (dash-dotted). All dimensions are those of Palahnuk et al. (40). They moved the focus of the side view across the width by 59 µm for C1 and 177 µm for C2 from the corner of the expansion, which places the two planes at the window centers.

**Table S1. Lagrangian histories of mid-plane seeds (medians; medium mesh).** Accumulated strain is $\int \dot{\varepsilon}\, dt$; the contraction strain of C1 is given with its interquartile range and uses the 49–60 seeds per condition whose pathlines reach the entry of the contraction.

| | | C2 | | | C1 | | | | |
|---|---|---|---|---|---|---|---|---|---|
| Condition | Re | $t$ after throat (ms) | strain after throat | strain in contraction | $t$ after throat (ms) | strain after throat | strain in contraction | $t$ above $10^3$ $s^{-1}$ (ms) | peak $\dot{\varepsilon}$ ($s^{-1}$) |
| 4.17 cP, 100 | 4.4 | 2.56 | 2.16 | 2.42 | 0.37 | 1.35 | 24 [13, 57] | 6.0 | $1.2 \times 10^4$ |
| 4.17 cP, 200 | 8.7 | 1.27 | 2.15 | 2.42 | 0.20 | 1.43 | 26 [15, 57] | 4.3 | $2.6 \times 10^4$ |
| 4.17 cP, 400 | 17.5 | 0.63 | 2.12 | 2.44 | 0.12 | 1.61 | 35 [21, 65] | 3.4 | $6.4 \times 10^4$ |
| 2.05 cP, 100 | 8.8 | 2.54 | 2.15 | 2.42 | 0.40 | 1.43 | 26 [15, 57] | 6.6 | $1.3 \times 10^4$ |
| 2.05 cP, 200 | 17.6 | 1.26 | 2.12 | 2.44 | 0.23 | 1.62 | 35 [21, 63] | 6.0 | $3.2 \times 10^4$ |
| 2.05 cP, 400 | 35.2 | 0.62 | 2.08 | 2.54 | 0.18 | 2.33 | 107 [45, 224] | 6.7 | $9.2 \times 10^4$ |

gradient is 3–4.5% in C1 and 2.2–2.3% in C2. At the highest Reynolds number the medium mesh differs from the fine one by 0.26% in C1 and 0.10% in C2, and the original solution lies 1.4% below the fine mesh in C1 (fig. S3C). All Lagrangian quantities use the medium mesh (table S1). Those of C2 change by less than 0.3% from the medium to the fine mesh. Seeds 4.5 and 8.5 µm below the mid-plane take 7% and 31–32% longer to reach C2 and accumulate similar strains, within 3% after the throat and 9% in the contraction. In C1 their median contraction strains are 22–40, against 24–35 at the mid-plane, except at the highest Reynolds number (72 and 31, against 107).

#### Text S3. Per-condition statistics

Fig. S5 and table S2 give the per-condition statistics of the top view. The between-experiment standard deviation of $|\mathrm{DI}|$ is 0.046–0.105 in C1 and 0.012–0.035 in C2, and the intraclass correlation is 0.17–0.45 in C1 against 0–0.12 in C2. The corner window thus varies far more between experiments than the jet window. The effects reported by Palahnuk et al. (40) are recovered (fig. S6). The higher viscosity raises $|\mathrm{DI}|$ by 69–86% in C1 and 26–31% in C2, and at 4.17 cP C1 exceeds C2 by 18–27% (pooled +22% [10, 34]). At 2.05 cP the region effect is −12% [−31, 8] (pooled), an interval that includes no difference. Even so, the viscosity effect is 39% [11, 81] larger in C1 than in C2, so the medium and the window interact. A fourfold increase in flow rate raises $|\mathrm{DI}|$ by only 0.03–0.05 (C1 4.17 cP: +0.044 [0.016, 0.075]; C2: +0.053 [0.027, 0.080] and +0.047 [0.020, 0.074]; C1 2.05 cP: +0.030 [−0.011, 0.068]).

The only significant angle difference between the media at the same flow rate is in C1 at 200 µL $min^{-1}$, where the 2.05 cP cells are rotated by $-10.7^\circ$ [−16.5, −5.0] relative to the 4.17 cP cells. In the side view, $|\mathrm{DI}|$ is 0.21–0.25 in all twelve conditions, with no significant viscosity or region effect, and the ratios of the seven pairs are 1.01–1.14 in both windows (fig. S8). The sign of the side-view DI does differ between conditions, and Palahnuk et al. (40) compared it. In C1 at 2.05 cP the share of cells with a positive side-view DI rises from 0.40 to 0.65 between 100 and 400 µL $min^{-1}$, against 0.39–0.47 at 4.17 cP, while the signed means are only −0.03 to +0.06.

#### Text S4. Confounders of the medium effect

Table 3 of the main text bounds five other differences between the members of a pair, or for the osmolality gives the sign of its effect. This text gives the details.

**Exposure blur.** During the 3 µs exposure (40) a cell moving at speed $v$ sweeps a distance of 3 µs×$v$. With the reconstructed speeds at the window seeds (medians 0.07–0.46 m/s), this is 0.2–0.8 µm in C2 and 0.4–1.4 µm in C1. We bounded the effect of this blur on the ratios. Each condition was modeled as one ellipse, with the measured mean $|\mathrm{DI}|$ and axial-mean angle and an area-equivalent diameter of 6.5, 7.5 or 8.5 µm, moving along the median flow direction. The exposure-averaged image was thresholded at half contrast, or at 5% of full contrast as the worst

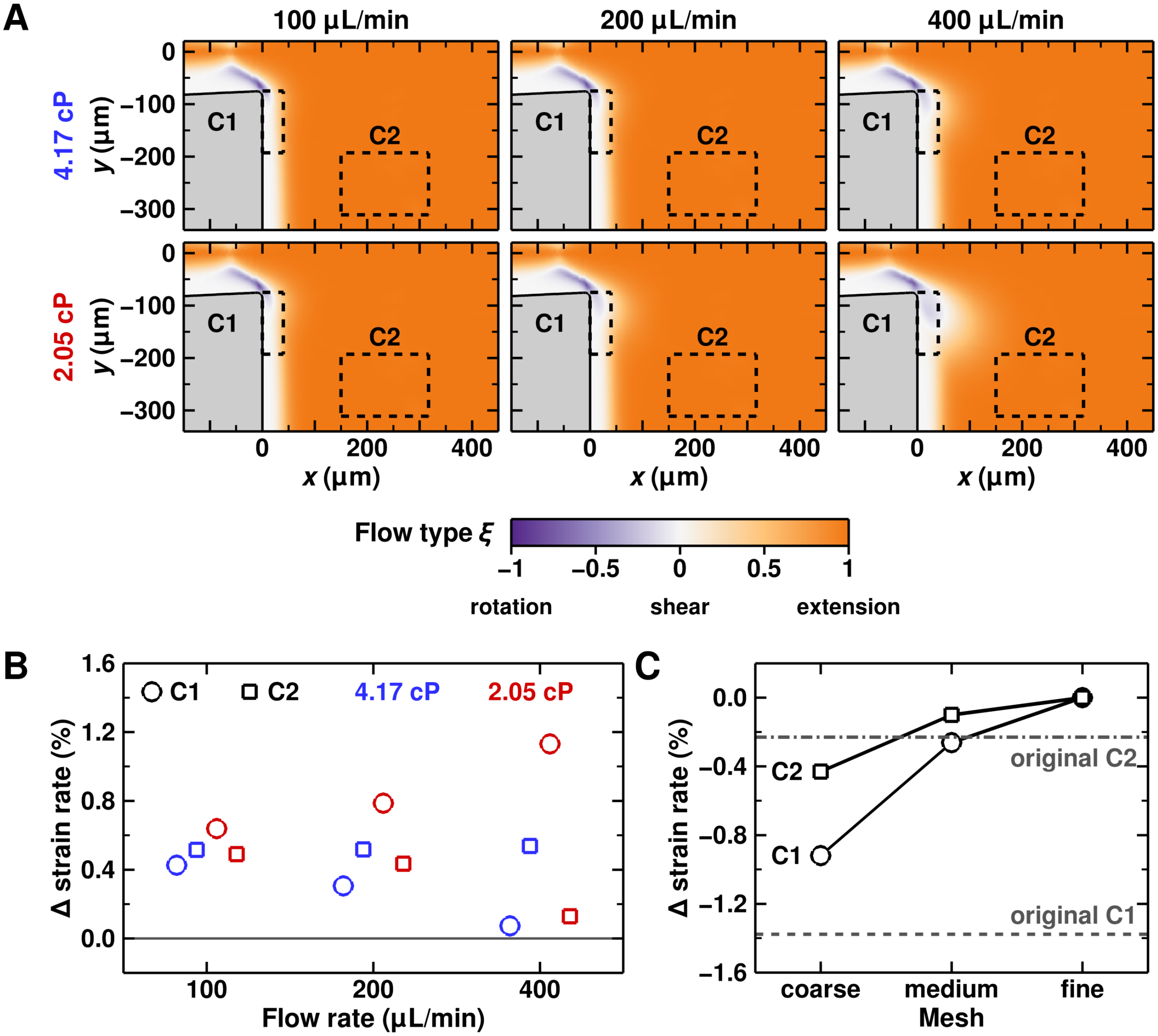



**Fig. S3. Flow type in the windows and verification of the three-dimensional reconstruction.** (**A**) Flow-type parameter $\xi$ in the mid-plane for the six conditions (rows, medium; columns, flow rate), from the velocity-gradient fields of Palahnuk et al. (40); dashed rectangles mark the windows. C1 sits in the shear layer along the corner, C2 in the irrotational expanding jet. (**B**) Difference between the window-mean strain rate of our medium mesh and that of the original mid-plane fields, $100\,(\dot{\varepsilon}_{\text{ours}}/\dot{\varepsilon}_{\text{orig}} - 1)$, in C1 (circles) and C2 (squares) at 4.17 cP (blue) and 2.05 cP (red). (**C**) Mesh convergence at 2.05 cP and $400\,\mu\text{L}\,\text{min}^{-1}$: window-mean strain rate relative to the finest mesh, with the original values as horizontal lines (dashed, C1; dash-dotted, C2).

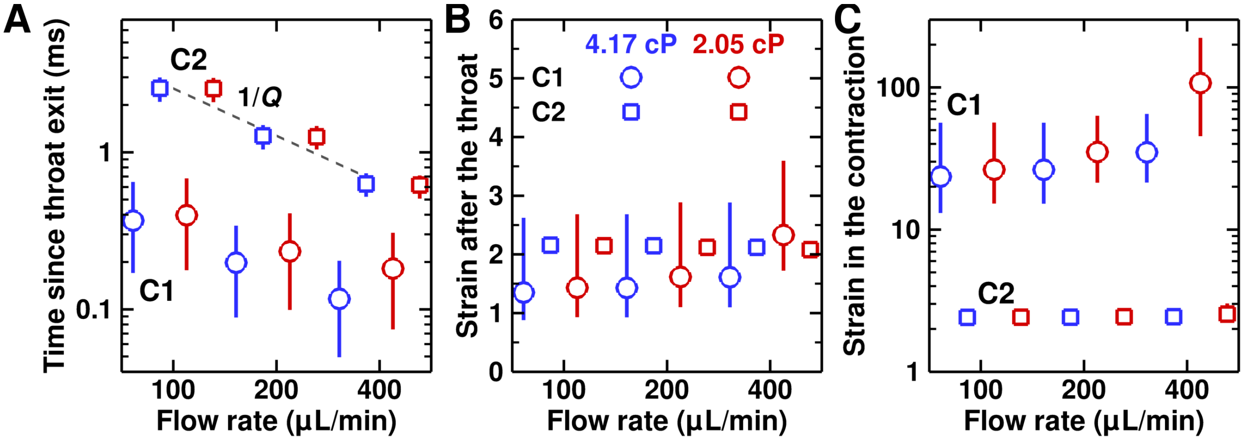


**Fig. S4. Lagrangian histories of the conditions.** Time since the throat exit (**A**), strain after the throat (**B**) and strain in the contraction (**C**) along the mid-plane pathlines through C1 (circles) and C2 (squares) against flow rate, at 4.17 cP (blue) and 2.05 cP (red): medians and interquartile ranges over 60 (C1) or 96 (C2) pathlines per condition (49–60 in C1 for C), with the two media side by side; the dashed line in (A) scales as $1/Q$. The medians are listed in table S1.

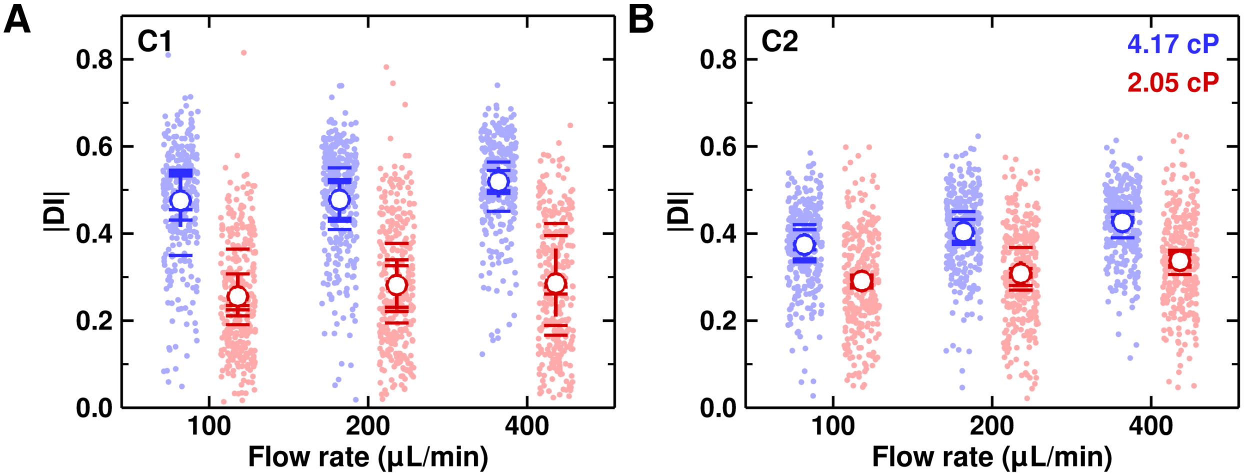


**Fig. S5. Top-view** $|\mathrm{DI}|$ **per condition.** All cells (dots), experiment means (bars) and condition means with 95% hierarchical-bootstrap intervals (circles), in C1 (**A**) and C2 (**B**), at 4.17 cP (blue) and 2.05 cP (red) and three flow rates. Each condition comprises 300 cells from six experiments.

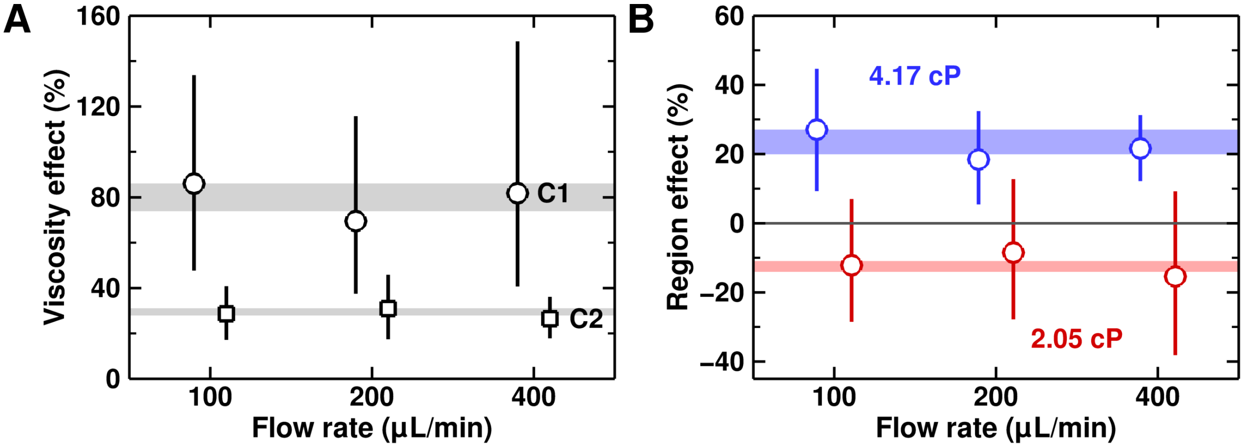


**Fig. S6. Viscosity and region effects on top-view** $|\mathrm{DI}|$**.** (**A**) Viscosity effect, the increase of $|\mathrm{DI}|$ at 4.17 cP over 2.05 cP, in C1 (circles) and C2 (squares). (**B**) Region effect, the excess of $|\mathrm{DI}|$ in C1 over C2, at 4.17 cP (blue) and 2.05 cP (red). Intervals are 95% intervals from experiment means (six experiments of 50 cells per condition). Shading marks the ranges reported in Palahnuk et al. (40). The region effect at 2.05 cP is not significant.

**Table S2. Top-view statistics.** Mean $|\mathrm{DI}|$ and axial mean angle of the major axis (degrees, counter-clockwise from $+x$) with 95% hierarchical-bootstrap intervals.

| | | $100\,\mu\mathrm{L\,min}^{-1}$ | $200\,\mu\mathrm{L\,min}^{-1}$ | $400\,\mu\mathrm{L\,min}^{-1}$ |
|---|---|---|---|---|
| $\lvert\mathrm{DI}\rvert$ | C1, 4.17 cP | 0.475 [0.415, 0.529] | 0.478 [0.431, 0.523] | 0.519 [0.483, 0.553] |
| | C1, 2.05 cP | 0.256 [0.210, 0.310] | 0.282 [0.226, 0.338] | 0.286 [0.209, 0.366] |
| | C2, 4.17 cP | 0.374 [0.347, 0.402] | 0.403 [0.379, 0.429] | 0.427 [0.409, 0.443] |
| | C2, 2.05 cP | 0.291 [0.275, 0.306] | 0.308 [0.281, 0.337] | 0.338 [0.317, 0.357] |
| $\theta$ | C1, 4.17 cP | −57.2 [−61.7, −53.9] | −55.8 [−59.3, −51.6] | −55.7 [−62.2, −49.6] |
| | C1, 2.05 cP | −61.5 [−65.2, −57.3] | −66.5 [−70.6, −62.0] | −59.4 [−62.9, −56.4] |
| | C2, 4.17 cP | 35.8 [30.2, 41.1] | 32.7 [26.0, 39.9] | 29.2 [24.5, 34.6] |
| | C2, 2.05 cP | 31.2 [26.1, 34.8] | 25.8 [21.0, 30.8] | 28.4 [24.2, 32.7] |

case, since that threshold approaches the outline of the whole swept area. DI was then taken from the second moments of the binarized region. At half contrast the blur changes no pair ratio by more than 0.003. In the worst case (5% threshold, 90th-percentile speed, 6.5 µm cell), removing the blur would raise the C2 matched-stress ratios from 0.82 and 0.84 to 0.86 and 0.92 and the C2 same-flow-rate ratios by at most 0.03. It would lower all C1 ratios and the C2 matched-Reynolds ratios, and so strengthen the effect. The signs follow from the geometry. In C2 the cells move at 69–78° to their major axis, so blur makes them look rounder, and the 2.05 cP cells of a matched-stress pair move twice as fast. In C1 they move within 18–30° of their major axis, and blur makes them look more elongated.

**Optical contrast.** The media contain 13.5 and 6.5 wt% dextran and so differ in refractive index, which could shift the segmented outline of every cell by a similar amount. A uniformly enlarged outline makes every cell look rounder by a factor that, like the medium factor, does not depend on the stress. For an ellipse with an area-equivalent diameter of 7.5 µm and $|\mathrm{DI}| = 0.3$–$0.5$, a factor of 0.83 requires the outline in the 2.05 cP medium to lie 0.81–0.89 µm further out, which makes the apparent area 1.50–1.60 times larger, and a factor of 0.60 requires 2.62–2.89 µm, or 2.95–3.37 times the area. The side view, imaged in the same media, shows no reduction (ratios 1.01–1.14; main text), whereas an outline error tied to the medium would act in both views.

**Cell-scale inertia.** The cell Reynolds number $\rho\dot{\varepsilon}R_0^2/\mu$, with the cell radius $R_0 = 4\,\mathrm{\mu m}$ and the window-mean strain rate, is at most 0.073 (C1, 2.05 cP, $400\,\mathrm{\mu L\,min^{-1}}$) and at most 0.007 in C2. The inertia of the flow itself is part of the history that the matched-Reynolds pairs hold fixed.

**Depth.** The top view is focused on the mid-plane with a depth of field below 1 µm, so the imaged cells lie at the mid-plane; the side view, through a 40× objective, has a depth of field of 0.5–2 µm and is focused at the window center (Materials and Methods). As a check, on seeds 0.5, 4.5 and 8.5 µm below the mid-plane, the matched-Reynolds pairs keep a stress ratio of 0.245–0.246 and a ratio of accumulated strains of 1.000–1.002 in both windows. The C2 matched-stress pairs keep a stress ratio of 0.99–1.01 and a strain ratio of 0.97–0.99. These pairs remain matched at all three depths. The separable law does not depend on the depth either. Refitted with the median seed stresses of any of the three planes instead of the window means, its exponent changes by at most 0.004 and its medium factor by at most 0.004 in both windows.

**Osmolality.** The two media differ in osmolality: 321 mOsm/kg at 4.17 cP and 294 mOsm/kg at 2.05 cP (40). Red cell volume is linear in the reciprocal osmolality between 190 and 480 mOsm/kg, with an osmotic dead space of 0.40–0.44 of the isotonic volume (43). The cells in the 4.17 cP medium are therefore about 5% (4.7–5.0%) smaller in volume. Shrinkage raises both the surface-to-volume ratio and the hemoglobin concentration of a cell, and these act on its deformation in opposite directions. Osmotic-gradient ektacytometry measures the balance. Normal cells deform most near 290 mOsm/kg and less as the osmolality rises above it, because the cytosol becomes more viscous as the cells lose water (44). The 2.05 cP medium is thus near the optimum and the 4.17 cP medium on its hypertonic side. If the osmolality acts here as in the ektacytometer, it lowers the deformation in the more viscous medium. It then works against the observed effect and cannot produce it. The ektacytometer applied 17 Pa in a 32.6 cP medium, so we take from it only the sign.

#### Text S5. Distribution of $|\mathrm{DI}|$ in the shear-dominated window and the round-looking cells

We compared three Gaussian models of the 300 values of each condition by the Bayesian information criterion (BIC). The first is a single Gaussian. The second has one mean per experiment, with a common or a separate width. The third is a mixture of two components shared by the six experiments, with one weight per experiment or one for all. The second model reads the experiments as populations with different means, the third as the same two components in different proportions. For C1 at 2.05 cP the mixture is preferred at 100 and $200\,\mathrm{\mu L\,min^{-1}}$, with a BIC lower by 9.7 and 23.2 than with one mean per experiment. At $400\,\mathrm{\mu L\,min^{-1}}$ the per-experiment means are preferred, by 3.5. The two components are round-looking cells, with $|\mathrm{DI}| = 0.16$–$0.17$ and a standard deviation of 0.07, and elongated cells, with $|\mathrm{DI}| = 0.38$–$0.40$ and 0.09–0.12. At 4.17 cP the fitted components overlap (0.37–0.45 and 0.54–0.57) and describe a single skewed population. In C2 at 2.05 cP a single Gaussian is preferred at every flow rate. At 4.17 cP one mean and one width per experiment are preferred, except at $400\,\mathrm{\mu L\,min^{-1}}$, where a mixture with one weight for all experiments is preferred. Its components overlap (0.39 and 0.47, standard deviations 0.085 and 0.043) and again describe a single skewed population.

A Gaussian cannot be skewed, however, and $|\mathrm{DI}|$ cannot be negative. We also fitted one Beta distribution per experiment (one mean per experiment, a common precision) and a mixture of two

Beta components with one weight per experiment. For C1 at 2.05 cP the Beta populations have the lowest BIC at every flow rate, lower by 6.2, 3.9 and 2.0 than the Beta mixture and by 11.8, 8.5 and 15.3 than the Gaussian mixture. The Akaike criterion, which penalizes parameters less, prefers the Beta mixture, by 4.9–9.1. The data thus allow two readings: two components whose proportions vary between samples, or one skewed population whose mean varies between samples. In the first reading the components hardly depend on the distribution family (Beta: 0.18–0.20 and 0.40–0.41).

Steady shear, too, argues against rolling discs in C1. In the state diagram of Mauer et al. (31), cells roll only below a dimensionless shear rate $\dot{\gamma}\mu d/\mu_s$ of about 0.4, at viscosity contrasts up to 10, and tank-tread at high rates when $\lambda$ is below about 3.2. With their $d = 6.5\,\mathrm{µm}$ and $\mu_s = 4.8\,\mathrm{µN\,m^{-1}}$, the window-mean shear rates of C1 ($2\dot{\varepsilon}$, Table 1 of the main text) give 18–131. Their diagram extends only to a dimensionless shear rate of about 3 and describes steady shear, so it gives an expectation, not a test.

A property of the sample that sets the share of round-looking cells at 2.05 cP but not at 4.17 cP, and in shear but not in extension, would fit a difference in the viscosity contrast between cells. The cytosolic viscosity varies with the hemoglobin concentration and rises with cell age (3, 50), and the nominal $\lambda = 2.93$ assumes 6 cP. Both the internal viscosity (37) and the membrane viscosity (50) are higher in old cells than in young ones. In a rheoscope at a shear stress of 50 Pa in isotonic media of 5.55 and 11.1 cP, most old cells tumbled while young cells took a stable orientation and deformed, and at the osmolality where half of the cells deformed, the ratio of internal to external viscosity, computed from the hemoglobin concentration, was similar for both ages and both media (1.75 to 2.74) (37). In an ektacytometer, cells in a 5.2 cP medium oriented without deforming, the densest 10% did not deform appreciably at 10.2 cP, and only the densest 1% showed reduced deformability at 21.6 cP (3). Between eight healthy donors, the rise of the elongation with the shear rate at 14.6 cP correlated poorly with that at 104 cP, which indicates a large influence of the viscous properties of the cells (39). In microchannels, too, cells in the same flow take a broad distribution of states, which simulations reproduce with a spread of the shear modulus between cells (51). Per-donor red-cell indices, such as the mean corpuscular hemoglobin concentration and the mean corpuscular volume, would test this.

#### Text S6. Droplet closures with a constant added to the relaxation time

Both closures ignore the membrane viscosity, which adds a dissipation of its own, separate from those of the cytosol and the medium (46, 47). The simplest way to represent it in the droplet framework is a constant added to the relaxation time, $T(\mu) = \tau_0 + c\mu/f_1(\lambda)$, where $\tau_0 = 0$ is the MM closure. At a given viscosity only $T$ enters Eq. 2, so the two media determine two relaxation times, and $\tau_0, c \geq 0$ confine their ratio $T(2.05\,\mathrm{cP})/T(4.17\,\mathrm{cP})$ to [0.76, 1]. We fitted $(\tau_0, c)$ to the mean $|\mathrm{DI}|$ of C2, with and without a common scale factor $k$, and to that of both windows. Every fit had to respect the membrane area. At the median seed of every condition, the largest eigenvalue of $\mathbf{A}$, which is the squared ratio of the longest semi-axis to the equivalent-volume radius, may not exceed 7.95. This is the value for a prolate spheroid with the area and volume of the RBC model of our previous work ($132.9\,\mathrm{µm}^2$, $92.5\,\mathrm{µm}^3$; major axis 15.8 µm; Fig. 6A) (2, 7, 48, 49).

The data do not identify $\tau_0$. Fitted to C2 with a scale factor, $\chi^2$ stays between 10.2 and 11.9 for $\tau_0$ between 0 and 2 ms, while the ratio of the two relaxation times runs from 0.76 to 1. Only the magnitude is fixed, $T = 1.9$–$2.7$ ms, two to three times that of the MM closure, with $k = 0.85$. With these values the mid-plane C2 data are reproduced, with $\chi^2 = 10$ against 420 for the MM closure, flow-rate ratios of 1.05 and 1.14 against 1.14 and 1.16, and five of the seven C2 pair ratios within their intervals, the other two within 0.005 of them. The average over the three seed planes is not reproduced (flow-rate ratios 1.44–1.45, matched-stress ratios 1.13–1.23).

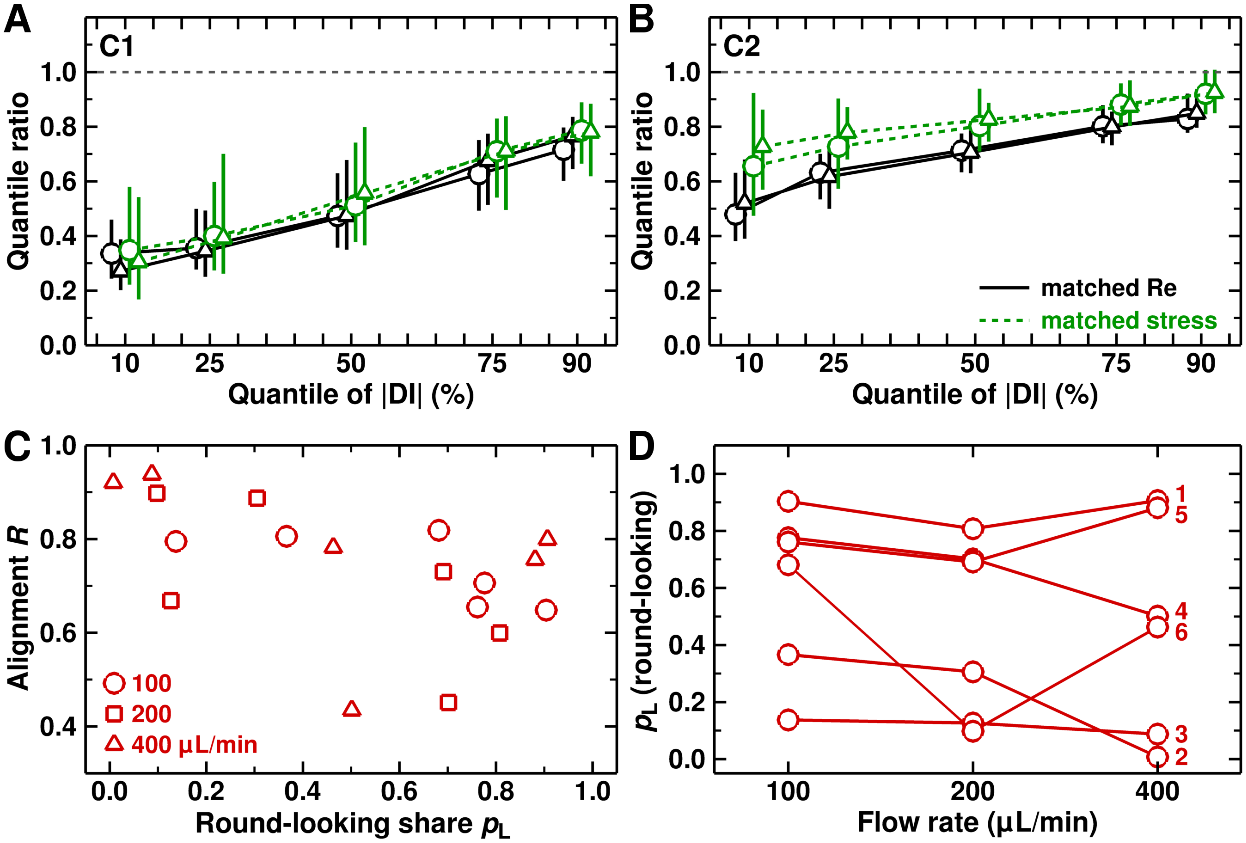



**Fig. S7. Quantile ratios in both windows and the round-looking share per experiment in C1.** (**A** and **B**) Quantile ratio of top-view |DI|, 2.05 cP over 4.17 cP, for the matched-Reynolds (black) and matched-stress pairs (green) in C1 (A) and C2 (B); circles, the lower-flow pair of each kind, 200 : 100 (matched Reynolds number) and 100 : 200 $\mathrm{µL\,min^{-1}}$ (matched stress) at 4.17 : 2.05 cP; triangles, the higher-flow pair, 400 : 200 and 200 : 400 $\mathrm{µL\,min^{-1}}$ (Table 2 of the main text). The horizontal dashed lines mark no effect; intervals are 95% confidence intervals; each condition comprises 300 cells from six experiments. (**C**) Alignment $R$ (mean resultant length) of the top-view angles of each experiment against the round-looking share $p_L$, C1 at 2.05 cP; symbols give the flow rate. (**D**) Round-looking share $p_L$ of each experiment (numbered), C1 at 2.05 cP.

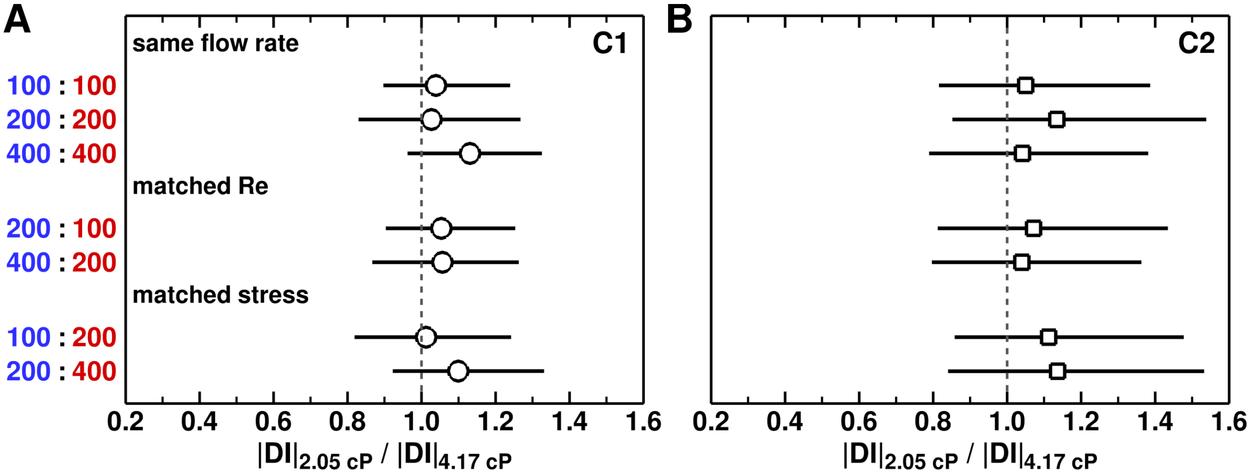



**Fig. S8. Side-view ratios.** Ratio of mean side-view |DI|, 2.05 cP over 4.17 cP, with 95% intervals, for each pair of conditions in C1 (**A**) and C2 (**B**); row labels give the flow rates in $\mu L\,min^{-1}$ at 4.17 cP (blue) and 2.05 cP (red). The dashed line marks no effect. Each condition comprises 300 cells per view from six experiments. The top-view ratios are shown in Fig. 3, D and E, of the main text.

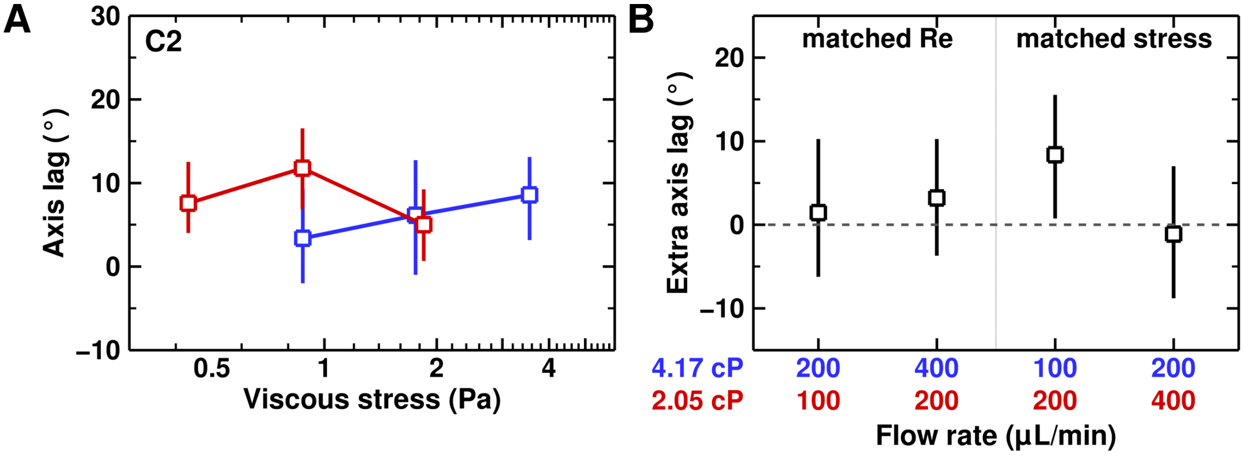



**Fig. S9. Orientation of the cells in C2.** (**A**) Lag of the axial-mean major axis behind the stretching axis of window C2 against the window-mean viscous stress, with 95% hierarchical-bootstrap intervals, for 4.17 cP (blue) and 2.05 cP (red); within each medium the flow rate rises with the stress (100, 200 and 400 $\mu L\,min^{-1}$). (**B**) Extra lag at 2.05 cP in the two matched-Reynolds and the two matched-stress pairs (flow rates under the axis), corrected for the difference between the stretching axes of the two conditions, with 95% intervals. Each condition comprises 300 cells from six experiments. Window C1 is shown in Fig. 5, B and C, of the main text.

**Table S3. Mean $|\mathrm{DI}|$ of the droplet closures along mid-plane pathlines against the experiment.** Values at 100 / 200 / 400 $\mu L\,min^{-1}$.

| Window | Viscosity | Experiment | MM | Modified closure (24) |
| --- | --- | --- | --- | --- |
| C1 | 4.17 cP | 0.475 / 0.478 / 0.519 | 0.387 / 0.418 / 0.494 | 0.348 / 0.400 / 0.463 |
| C1 | 2.05 cP | 0.256 / 0.282 / 0.286 | 0.256 / 0.313 / 0.394 | 0.236 / 0.282 / 0.366 |
| C2 | 4.17 cP | 0.374 / 0.403 / 0.427 | 0.348 / 0.471 / 0.471 | 0.395 / 0.468 / 0.512 |
| C2 | 2.05 cP | 0.291 / 0.308 / 0.338 | 0.150 / 0.295 / 0.403 | 0.249 / 0.336 / 0.382 |

No fit that stays within the area limit reproduces C1. The area-limited fits give flow-rate ratios of 1.33–1.49 (1.09 and 1.12 in the data) and matched-stress ratios of 0.83–0.96 (0.59 and 0.60). Only very long relaxation times, $T \gtrsim 30$ ms, with which the droplet deforms almost like the surrounding fluid, bring the C1 matched-stress ratios into their intervals. They do so at the cost of major axes of 28–32 µm (about twice the 15.8 µm of the spheroid at the area limit), a mid-plane $|\mathrm{DI}|$ of 0.81–0.82 in C1 at 4.17 cP (0.48–0.52 measured) and C2 angles of the wrong sign at 2.05 cP. In that limit the flow-rate ratio tends to 1 and the viscosity effect reduces to that of $f_2$, which does not depend on the stress. These are the two features of C1. The C1 data thus call for a deformation that is reached quickly and stops at a finite value. In a cell the finite membrane area sets such a value, whereas in the MM closure only a relaxation time limits the deformation.

The droplet model is deterministic, so the spread of its $|\mathrm{DI}|$ among the seeds of one condition is the part of the cell-to-cell spread that the flow history alone can produce. In C1 this spread is comparable to or larger than that observed within one experiment (variance ratio 0.67–1.60 at 2.05 cP and 1.43–4.97 at 4.17 cP). The excess lies at the low end. The model has almost undeformed cells from the low-strain-rate part of the window (tenth percentile 0.09–0.29 at 4.17 cP), which the data lack (0.29–0.38). The spread between experiments cannot come from the flow history, which is the same in every experiment.

**Data S1. Per-cell data.** Deformation index of every imaged cell in the top view (plane 1) and the side view (plane 2), and orientation angle of every imaged cell in the top view, for the two windows, the two media and the three flow rates of Palahnuk et al. (40) (Excel workbook; 300 cells per condition and plane). Text S1 describes the conventions of the data.
